# Mevalonate pathway inhibition sustains GSDMD-independent IL-1β release with limited macrophage lysis

**DOI:** 10.64898/2026.12.07.771764

**Authors:** Yuning Cao, Kang Fu, Mengyu Wu, Guimei Jiang, Ningning Cai, Jing Xue, Xiaoning Li, Xianqiang Ma, Yang Yang, Yan Shi, Yufei Xia, Jian Zhou, Shuxiang Li, Jilai Li, Qiancheng Zhao, Xiaorui Chen, Eric Oldfield, Xiaoyu Hu, Yonghui Zhang

## Abstract

Inflammasomes activate caspase-1 to process pro-IL-1β and cleave gasdermin D (GSDMD). Inflammatory magnitude and persistence depend on NF-κB-dependent priming, inflammasome activation, and responder-cell fate. We show that mevalonate-pathway inhibition (MVAi) with statins or bisphosphonates regulates all three checkpoints. MVAi enhanced priming through several nonsterol processes and enabled Pyrin-dependent caspase-1 activation in LPS-stimulated macrophages. Yet GSDMD cleavage did not cause widespread lysis: its pore-forming N-terminal fragment remained predominantly cytosolic, macrophages retained phagocytic activity, and IL-1β release continued. Extracellular mature IL-1β accumulation persisted after *Gsdmd* deletion, indicating GSDMD-independent release. The amplified response was linked to reduced geranylgeranyl diphosphate (GGPP) availability; GGPP rose transiently during infection and innate stimulation. *In vivo*, MVAi strengthened antibacterial defense and, in a vaccine formulation with an innate agonist, elicited Th17 responses following vaccination, whereas GGPP supplementation attenuated colitis. These findings identify nonsterol mevalonate metabolism as a regulator of inflammatory magnitude and persistence across priming, Pyrin activation, and sustained cytokine release.

## INTRODUCTION

Inflammasomes convert innate sensing into IL-1β maturation and release. This response is conventionally organized around two stages. NF-κB-dependent priming supplies pro-IL-1β and inflammasome components (signal 1), whereas inflammasome assembly activates caspase-1 to process pro-IL-1β and cleave gasdermin D (GSDMD) (signal 2)^1–4^. The pore-forming GSDMD N-terminal fragment (GSDMD-N) inserts into plasma membranes to drive IL-1β release and pyroptotic death^5,6^. Cytokine release and cell death, however, need not coincide. Living macrophages can release IL-1β through sublytic GSDMD pores or through GSDMD-independent routes^7,8^, whereas single-cell analysis of primary human monocytes showed that a small GSDMD-dependent pyroptotic fraction accounted for most extracellular IL-1β after canonical NLRP3 activation^9^. Responder-cell fate therefore defines a third stage of regulation that helps determine how much IL-1β is released and how long the inflammatory response persists.

The Pyrin inflammasome senses both microbial virulence and metabolic homeostasis. Bacterial toxins that inactivate RhoA relieve RhoA-dependent inhibition of Pyrin^10^. Restriction of nonsterol mevalonate metabolism engages this surveillance axis from within the host cell. Geranylgeranyl diphosphate (GGPP), a nonsterol product of the pathway, is the lipid donor required for RhoA geranylgeranylation and function^11–13^. Limiting GGPP availability impairs RhoA activity and thereby permits Pyrin activation^14^. In humans, deficient isoprenoid synthesis in mevalonate kinase deficiency is associated with excessive IL-1β secretion and recurrent autoinflammation^15^. GGPP-dependent prenylation of other small GTPases also restrains TLR–NF-κB signaling, linking GGPP availability to the strength of microbial priming^16,17^. GGPP restriction therefore has two immunological consequences: it amplifies priming by an external microbial stimulus and is itself registered as an endogenous danger state through Pyrin. These linked effects have clinical relevance because statins and nitrogen-containing bisphosphonates are widely prescribed, inhibit distinct mevalonate-pathway enzymes and reduce GGPP availability along with other sterol and nonsterol products.

Here, we identify nonsterol mevalonate metabolism as an intrinsic regulator of inflammatory priming, Pyrin activation and cytokine release. In LPS-stimulated macrophages, mevalonate-pathway inhibition (MVAi) amplified NF-κB-dependent priming through several nonsterol processes and enabled Pyrin-dependent caspase-1 activation. Yet enhanced cytokine production and maturation did not culminate in rapid, widespread macrophage lysis. GSDMD-N remained predominantly cytosolic, and IL-1β release persisted independently of GSDMD in cultures that retained phagocytically active macrophages. Nonsterol mevalonate metabolism thus influenced both the strength of inflammasome responses and the cellular conditions that sustained their output. Endogenous GGPP rose transiently during infection and innate stimulation, consistent with increased metabolic support for inflammatory restraint. Pathway inhibition strengthened antibacterial defense and, when combined with a defined innate agonist in a vaccine formulation, enhanced antibody and T-cell responses, including Th17 responses; GGPP supplementation attenuated colitis. Together, these findings show that intrinsic restraint on inflammation requires metabolic support, with nonsterol mevalonate metabolism regulating cytokine production, maturation and sustained release.

## RESULTS

### Mevalonate-pathway inhibition sustains cytokine export with limited macrophage lysis

Simvastatin and zoledronate inhibit HMG-CoA reductase and farnesyl diphosphate synthase, respectively, restricting mevalonate metabolism at distinct steps^11,18^. We used both agents to investigate whether mevalonate-pathway inhibition (MVAi) at distinct steps produces a shared inflammatory phenotype. Pretreating bone marrow-derived macrophages (BMDMs) with either compound prior to LPS challenge markedly elevated extracellular IL-1β, TNF-α, and IL-6 levels relative to LPS alone over 24 h **(Figure 1A)**. This shared response occurred in vivo as well: MVAi-treated mice displayed elevated peritoneal lavage concentrations of IL-1β, TNF-α, and IL-6 following intraperitoneal LPS administration **(Figure 1B)**.

**Figure 1.**
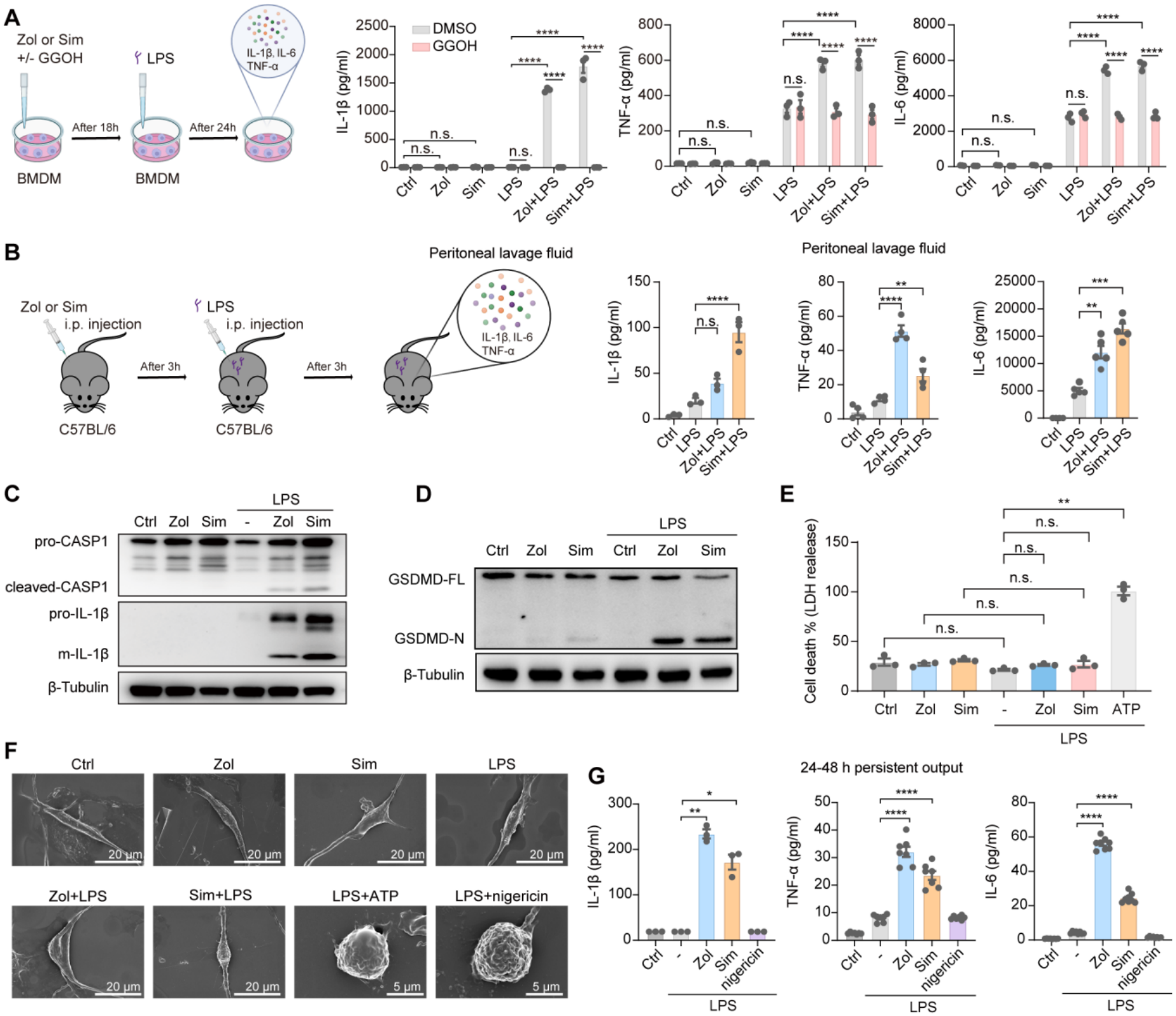
Mevalonate-pathway inhibition sustains cytokine release without widespread macrophage lysis. **(A)** Experimental schema (left) and IL-1β, TNF-α, and IL-6 concentrations (right) in BMDM supernatants after treatment with Zol (10 μM) or Sim (2.5 μM) for 18 h, followed by LPS stimulation (200 ng/ml) for 24 h. GGOH (40 μM) was added together with MVAi. Cytokines were measured by ELISA (n = 3 per group). **(B)** IL-1β, TNF-α, and IL-6 concentrations in peritoneal lavage fluid collected 3 h after intraperitoneal LPS challenge (0.5 mg/kg) from C57BL/6 mice pretreated with Zol (2 mg/kg) or Sim (5 mg/kg), measured by ELISA (n = 3−5 mice per group). **(C)** Immunoblot analysis of caspase-1 processing and IL-1β maturation in BMDM lysates (β-Tubulin) and culture supernatants after the indicated treatments. **(D)** Immunoblot analysis of full-length GSDMD (GSDMD-FL) and N-terminal GSDMD (GSDMD-N) in BMDM lysates after the indicated treatments. **(E)** LDH release from BMDMs after the indicated treatments (n = 3 per group). For canonical NLRP3 activation, BMDMs were stimulated with LPS (200 ng/ml) for 8 h, followed by ATP (5 mM) for 3 h. **(F)** Representative scanning electron microscopy images of BMDMs after the indicated treatments. For canonical NLRP3 activation, LPS-primed cells were treated with ATP or nigericin. Scale bars, 20 μm for the first six conditions and 5 μm for the ATP- and nigericin-treated conditions. **(G)** Continued cytokine release (24−48 h). BMDMs were treated with MVAi + LPS or with LPS (200 ng/ml) for 8 h followed by nigericin (10 μM). Culture medium was replaced at 24 h, and IL-1β, TNF-α, and IL-6 newly released into the fresh medium during the subsequent 24 h were measured by ELISA (n = 3−8 per group). Unless otherwise indicated, MVAi + LPS denotes treatment with Zol (10 μM) or Sim (2.5 μM) for 18 h, followed by LPS (200 ng/ml) for 24 h. Data are mean ± SEM. Data are representative of three [(A) to (E) and (G)] independent experiments. *p* values were determined with one-way ANOVA [(B), (E) and (G)] or two-way analysis of variance (ANOVA) (A). ns, not significant; \**p* < 0.05; \*\**p* < 0.01; \*\*\**p* < 0.001; \*\*\*\**p* < 0.0001.

Because reduced RhoA geranylgeranylation relieves Pyrin inhibition^14^, we assessed whether the increased extracellular IL-1β was accompanied by Pyrin-dependent processing. LPS alone induced pro-IL-1β expression without significant cleavage of caspase-1, IL-1β, or GSDMD. In contrast, MVAi plus LPS generated all three cleavage products without a separate inflammasome agonist **(Figures 1C and 1D)**. Genetic deletion confirmed that this processing required Pyrin: *Mefv*-deficient BMDMs showed marked reductions in caspase-1 maturation, pro-IL-1β cleavage, and secreted IL-1β following MVAi + LPS challenge **(Figures S1A and S1B)**. These results identified Pyrin-dependent IL-1β processing alongside a broader increase in inflammatory cytokine production.

Unexpectedly, caspase-1 processing and GSDMD cleavage during MVAi did not precipitate rapid pyroptosis. After 24 h of MVAi + LPS treatment, LDH release rose only marginally above baseline LPS controls and remained far lower than the acute lysis triggered by LPS + ATP^19^ **(Figure 1E)**. Imaging showed that MVAi plus LPS-treated macrophages remained adherent and structurally intact, while OVA-FITC uptake remained detectable **(Figures 1F and S1C)**.

Given the limited bulk lysis, we tested whether cytokine production was sustained. We replaced the medium at 24 h and measured newly accumulated cytokines during a second 24 h interval. IL-1β, TNF-α and IL-6 accumulated again in cultures treated with MVAi plus LPS, whereas little additional cytokine accumulated after nigericin treatment **(Figure 1G)**. Because the first-interval medium had been removed, cytokines recovered during the second interval represented new extracellular accumulation rather than carryover. Thus, pathway restriction coupled stronger inflammatory cytokine production and Pyrin activation to sustained release, rather than rapid, widespread loss of the macrophage population.

### Disruption of multiple nonsterol pathways amplifies inflammatory priming

As inflammasome activation can be considered at three key levels, we first examined whether MVAi affected the priming step. MVAi enhanced LPS-induced phosphorylation of p65 and IκBα, elevated inflammatory gene expression, and increased pro-IL-1β protein levels **(Figures 2A and 2B)**. These findings linked the broader cytokine response to enhanced NF-κB activation, which supports both TNF-α and IL-6 production and the precursor supply for IL-1β maturation.

**Figure 2.**
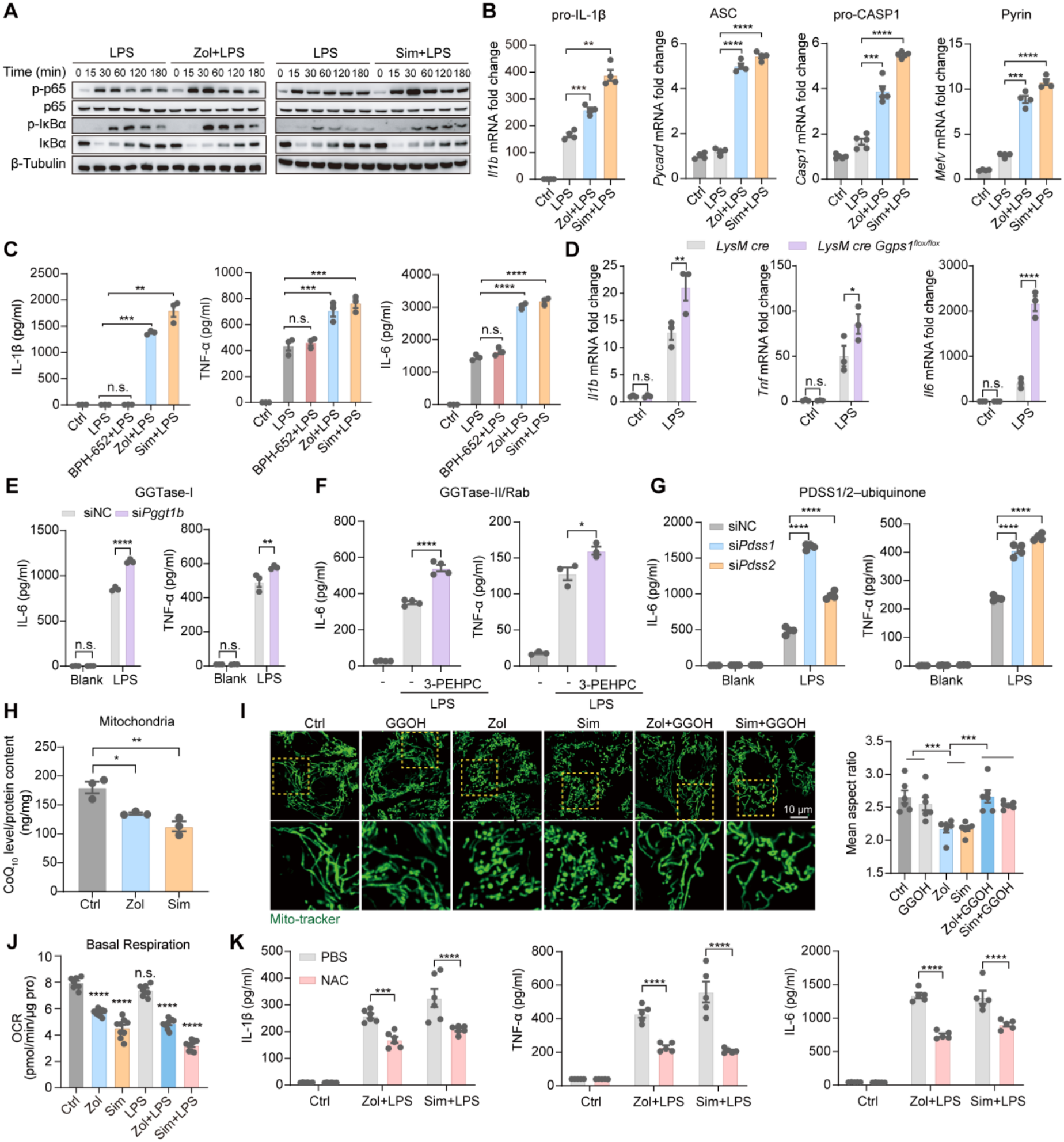
Disruption of multiple nonsterol processes enhances inflammatory priming. **(A)** Immunoblot analysis of NF-κB signaling in BMDMs treated with Zol or Sim for 18 h and stimulated with LPS for the indicated times. **(B)** *Il1b*, *Pycard*, *Casp1*, and *Mefv* mRNA in BMDMs treated with MVAi for 18 h and then stimulated with LPS (200 ng/ml) for 3 h, measured by qPCR (n = 4−5 per group). **(C)** IL-1β, TNF-α, and IL-6 concentrations in BMDM supernatants after treatment with the squalene synthase inhibitor BPH-652 (20 μM) or MVAi for 18 h, followed by LPS stimulation for 24 h. Cytokines were measured by ELISA (n = 3 per group). **(D)** *Il1b*, *Tnf*, and *Il6* mRNA in BMDMs from *LysM-cre Ggps1*^fl/fl^ mice and littermate controls after LPS (200 ng/ml) stimulation for 4 h, measured by qPCR (n = 3 per group). **(E)** IL-6 and TNF-α concentrations in supernatants of BMDMs transfected with control or *Pggt1b* siRNA, followed by stimulation with LPS (200 ng/ml) for 24 h, measured by ELISA (n = 3 per group). **(F)** IL-6 and TNF-α concentrations in supernatants of BMDMs treated with the GGTase-II inhibitor 3-PEHPC (1 mM) for 18 h, and then stimulated with LPS (200 ng/ml) for 24 h (n = 3−4 per group). **(G)** IL-6 and TNF-α in supernatants of BMDMs transfected with *Pdss1* or *Pdss2* siRNA, followed by stimulation with LPS (200 ng/ml) for 24 h, measured by ELISA (n = 3−4 per group). **(H)** Mitochondrial coenzyme Q10 (CoQ10; ubiquinone-10) abundance in THP-1 cells treated with MVAi (Zol, 10 μM; or Sim, 2.5 μM) for 24 h. CoQ10 was measured in isolated mitochondrial fractions and normalized to mitochondrial protein content (ng/mg protein) (n = 3 per group). **(I)** Representative confocal images of mitochondrial morphology in BMDMs treated with MVAi (Zol, 5 μM, or Sim, 2 μM), with or without GGOH (50 μM). Mitochondrial aspect ratios were quantified using ImageJ (n = 6 per group). Scale bars, 10 μm. **(J)** Basal respiration in BMDMs treated with MVAi, LPS, or the indicated combinations, measured using a Seahorse XFe96 extracellular flux analyzer (n = 7−10 per group). **(K)** ELISA quantification of IL-1β, TNF-α, and IL-6 in supernatants of BMDMs treated with Zol or Sim, with or without N-acetylcysteine (NAC), and then stimulated with LPS. NAC was added 5 h before MVAi at 10 mM and maintained at 30 mM throughout treatment (n = 5−6 per group). Unless otherwise indicated, MVAi + LPS denotes treatment with Zol (10 μM) or Sim (2.5 μM) for 18 h, followed by LPS (200 ng/ml) for 24 h. Data are mean ± SEM. Data are representative of three [(A) to (G) and (K)] independent experiments. *p* values were determined with one-way ANOVA [(B), (C), (F) and (H) to (J)] or two-way analysis of variance (ANOVA) [(D), (E), (G) and (K)]. ns, not significant; \**p* < 0.05; \*\**p* < 0.01; \*\*\**p* < 0.001; \*\*\*\**p* < 0.0001.

Because simvastatin and zoledronate inhibit enzymes upstream of multiple sterol and nonsterol products, we next examined the metabolic basis of this enhanced response. Exogenous geranylgeraniol (GGOH), which is converted intracellularly to geranylgeranyl diphosphate (GGPP)^20^, reversed MVAi-induced cytokine amplification. In contrast, selective inhibition of the sterol branch with the squalene synthase inhibitor BPH-652^21^ did not reproduce this increase **(Figures 1A and 2C)**. Myeloid-specific *Ggps1* deletion (*LysM-cre Ggps1^flox/flox^*) similarly elevated LPS-induced *Il1b*, *Tnf*, and *Il6* transcription in BMDMs without pharmacological treatment **(Figure 2D)**, implicating reduced GGPP availability in enhanced inflammatory priming.

We next mapped the specific nonsterol processes driving this enhancement. While impaired GGTase-I geranylgeranylation increases TLR–NF-κB output^16,17^, knock-down of *Pggt1b* upregulated LPS-induced TNF-α and IL-6 **(Figures 2E and S1D)**. Disrupting GGTase-II-dependent Rab prenylation using 3-PEHPC^22^ produced a similar elevation **(Figure 2F)**, establishing that cytokine amplification extends beyond GGTase-I signaling alone.

Ubiquinone synthesis also influenced this pathway. Silencing *Pdss1* or *Pdss2* heightened LPS-induced TNF-α and IL-6 production **(Figures 2G and S1E)**. MVAi depleted mitochondrial coenzyme Q10 in THP-1 cells and impaired respiration in BMDMs, whose mitochondrial networks changed from tubular to ring-shaped structures **(Figures 2H–2J and S1F)**. In MVAi-treated macrophages, N-acetylcysteine (NAC) restored mitochondrial structure, suppressed NF-κB phosphorylation, and reduced cytokine output **(Figures 2K, S1G and S1H)**. These data link MVAi-induced priming to ubiquinone loss and redox-sensitive mitochondrial dysfunction.

Overall, disrupting GGTase-I, Rab prenylation, or PDSS1–PDSS2-linked metabolism each strengthened the LPS-induced cytokine response. Enhanced priming under MVAi therefore could not be explained solely by the established GGTase-I pathway and instead involved multiple nonsterol processes. Expanded pro-IL-1β availability helped explain increased IL-1β production, but not how mature IL-1β continued to accumulate after GSDMD cleavage without rapid, widespread loss of the macrophage population.

### MVAi limits GSDMD membrane accumulation while IL-1β release remains GSDMD independent

Limited bulk lysis could nevertheless conceal IL-1β release from a small dying subset. Single-cell analysis of canonical NLRP3 activation in primary human monocytes found that a GSDMD-dependent pyroptotic minority supplied most extracellular IL-1β^9^. We therefore compared wild-type and *Gsdmd*-deficient BMDMs. *Gsdmd* deletion reduced nigericin-induced IL-1β release but did not reduce release after MVAi plus LPS **(Figures 3A and S2A)**. IL-1β release under MVAi therefore did not require GSDMD, arguing against a GSDMD-dependent pyroptotic minority as the principal explanation for the extracellular cytokine.

**Figure 3.**
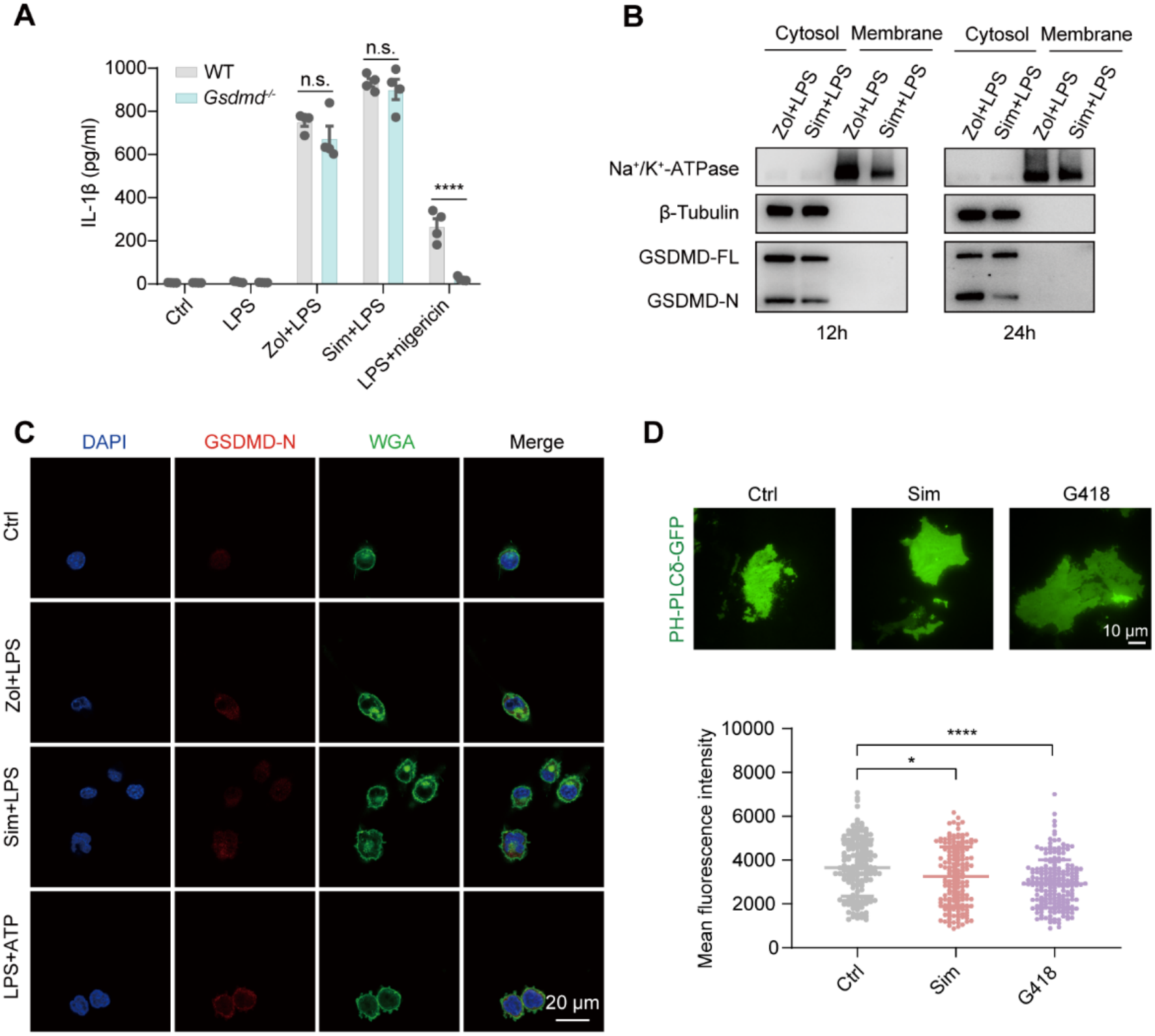
MVAi limits GSDMD membrane accumulation while IL-1β release remains GSDMD independent. **(A)** IL-1β concentrations in supernatants of WT and *Gsdmd*^⁻/⁻^ BMDMs treated with MVAi + LPS or stimulated with LPS (200 ng/ml) for 12 h followed by nigericin (10 μM) for 3 h, measured by ELISA (n = 4 per group). **(B)** Immunoblot analysis of full-length GSDMD (GSDMD-FL) and N-terminal GSDMD (GSDMD-N) in cytosolic and membrane fractions of BMDMs 12 or 24 h after LPS stimulation under GGPP-limiting conditions. β-Tubulin and Na⁺/K⁺-ATPase served as cytosolic and membrane markers, respectively. **(C)** Representative immunofluorescence images of N-GSDMD (red), wheat germ agglutinin (WGA; green), and nuclei (DAPI; blue) in THP-1 cells. Cells were pretreated with Zol (15 μM) or Sim (1.5 μM) for 18 h and stimulated with LPS (200 ng/ml) for 24 h, or treated with LPS (200 ng/ml) for 12 h followed by ATP (5 mM) for 3 h. Scale bars, 20 μm. **(D)** Total internal reflection fluorescence (TIRF) microscopy of plasma-membrane PtdIns(4,5)P2 (PI(4,5)P2) in 293T cells transfected with the PH-PLCδ-GFP for 12 h, followed by treatment with Sim (10 μM) or G418 (impairing the function of PI(4,5)P2 molecules, 10 mM)^30^ for 24h. Representative images (top) and mean membrane fluorescence intensity from at least 150 cells per group (bottom) are shown. Scale bars, 10 μm. Unless otherwise indicated, MVAi + LPS denotes treatment with Zol (10 μM) or Sim (2.5 μM) for 18 h, followed by LPS (200 ng/ml) for 24 h. Data are mean ± SEM. Data are representative of three [(A) and (B)] independent experiments. *p* values were determined with one-way ANOVA (D) or two-way analysis of variance (ANOVA) (A). ns, not significant; \**p* < 0.05; \*\**p* < 0.01; \*\*\**p* < 0.001; \*\*\*\**p* < 0.0001.

GSDMD cleavage generates a pore-forming fragment, but pore formation requires its recruitment to the plasma membrane. In BMDMs treated with MVAi plus LPS, GSDMD-N was recovered predominantly in the cytosolic rather than the membrane fraction **(Figure 3B)**. Imaging in THP-1 cells likewise showed predominantly intracellular GSDMD-N after MVAi plus LPS, whereas GSDMD-N accumulated at the cell periphery after LPS followed by ATP **(Figure 3C)**. Thus, MVAi generated the pore-forming fragment without the prominent plasma-membrane accumulation observed after acute NLRP3 activation.

One possible contributor was phosphatidylinositol 4,5-bisphosphate [PtdIns(4,5)P₂], a plasma-membrane lipid bound by GSDMD-N^5,6^. In 293T cells expressing the PH-PLCδ-GFP reporter, simvastatin reduced membrane-proximal fluorescence, and both drugs reduced the proportion of cells with peripheral reporter enrichment. In BMDMs, total PtdIns(4,5)P₂ was also lower after simvastatin plus LPS than after LPS alone **(Figures 3D, S2B and S2C)**. Reduced plasma-membrane accumulation of GSDMD-N therefore coincided with reduced abundance or peripheral enrichment of a lipid that supports its membrane binding.

### Mature IL-1β is recovered in membrane-enclosed extracellular material

We then asked how mature IL-1β still reached the extracellular space. Multivesicular bodies can fuse with lysosomes for degradation or with the plasma membrane to release extracellular vesicles (EVs)^23^, and EV-associated IL-1β export has already been reported in macrophages^24^. Given that MVAi impairs GGTase-II-dependent Rab prenylation and delays endosome–lysosome fusion^25^, we reasoned that cargo might be redirected toward the EV route instead. EV-enriched preparations from MVAi-treated cultures indeed contained mature IL-1β, and GGOH reduced its recovery **(Figure 4A)**. Particle counts and total EV protein were unchanged, but CD63, CD9, and flotillin-2 were enriched relative to preparations from untreated cultures, pointing to a shift in vesicle composition rather than yield **(Figures 4B and 4C**; characterization reported according to Welsh et al.^26^). Proteinase K degraded β-tubulin and pro-IL-1β but left mature IL-1β and Alix intact, an effect reversed by detergent **(Figure 4D)**: the precursor remained protease-accessible while the mature cytokine behaved as cargo within a membrane-enclosed compartment. IL-1β also colocalized with CD63 in MVAi-treated macrophages **(Figure 4E)**. These findings together support a membrane-enclosed component of mature IL-1β release under GGPP limitation.

**Figure 4.**
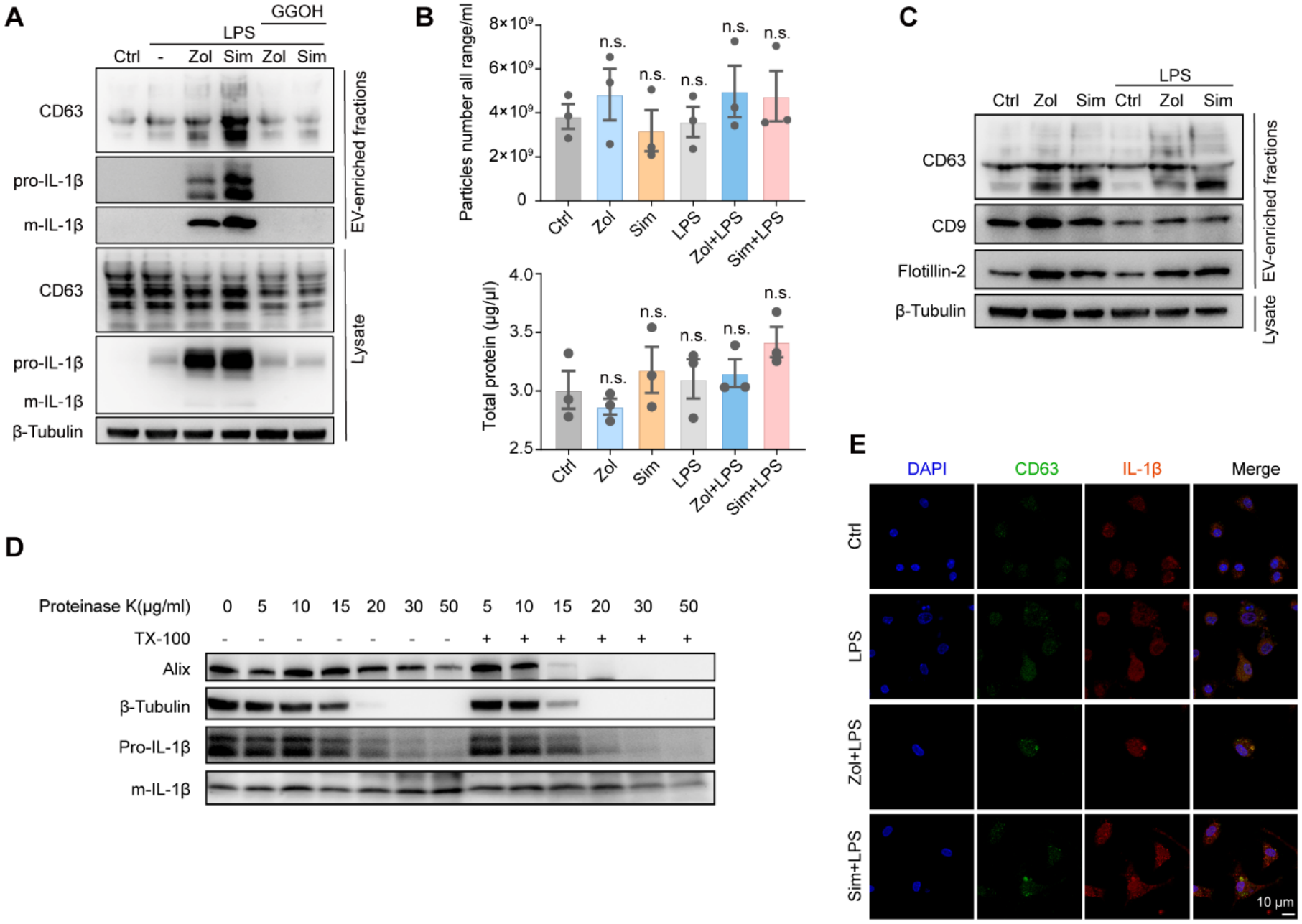
Mature IL-1β is recovered in membrane-enclosed extracellular material. **(A)** Immunoblot analysis of CD63, pro-IL-1β, and mature IL-1β in extracellular vesicle (EV)-enriched fractions and corresponding cell lysates from BMDMs treated with MVAi + LPS, with or without GGOH (40 μM). **(B)** NanoSight analysis of total particle concentration and BCA analysis of protein concentration in EV-enriched fractions isolated from the supernatants of BMDMs treated with MVAi, LPS or MVAi + LPS (n = 3 per group). **(C)** Immunoblot analysis of the EV markers CD63, CD9, and Flotillin-2 in EV-enriched fractions isolated from the supernatants of BMDMs treated with MVAi, LPS or MVAi + LPS. β-Tubulin in the corresponding cell lysates served as a control. **(D)** Immunoblot analysis of Alix, β-Tubulin, and IL-1β in EV-enriched fractions isolated from the supernatants of Sim + LPS-treated BMDMs and incubated with proteinase K and/or Triton X-100 at the indicated concentrations. **(E)** Representative confocal images of CD63 and IL-1β staining in BMDMs treated with Zol (10 μM) or Sim (2.5 μM) for 18 h, followed by LPS (200 ng/ml) stimulation for 6 h. Scale bars, 10 μm. Unless otherwise indicated, MVAi + LPS denotes treatment with Zol (10 μM) or Sim (2.5 μM) for 18 h followed by LPS (200 ng/ml) for 24 h. Data are mean ± SEM. Data are representative of three [(A) to (D)] independent experiments. *p* values were determined with one-way ANOVA (B). ns, not significant; \**p* < 0.05; \*\**p* < 0.01; \*\*\**p* < 0.001; \*\*\*\**p* < 0.0001.

Thus, MVAi combined reduced plasma-membrane accumulation of GSDMD-N with sustained GSDMD-independent IL-1β release, including a membrane-enclosed component.

### Mevalonate flux controls protective host defense and pathological inflammation

MVAi enhanced priming, enabled Pyrin activation and sustained cytokine release with limited lysis. Together with the genetic and metabolite-rescue experiments, these findings supported a role for GGPP in restraining inflammation. We therefore tested whether GGPP abundance itself changed during innate immune activation. In C57BL/6 mice, *Listeria monocytogenes* infection raised GGPP concentrations in plasma and spleen, while *Pseudomonas aeruginosa* infection increased splenic GGPP **(Figures 5A and 5B)**. Likewise, systemic LPS elevated plasma and peritoneal GGPP levels, and poly(I:C) administration increased plasma GGPP **(Figures 5C and 5D)**.

**Figure 5.**
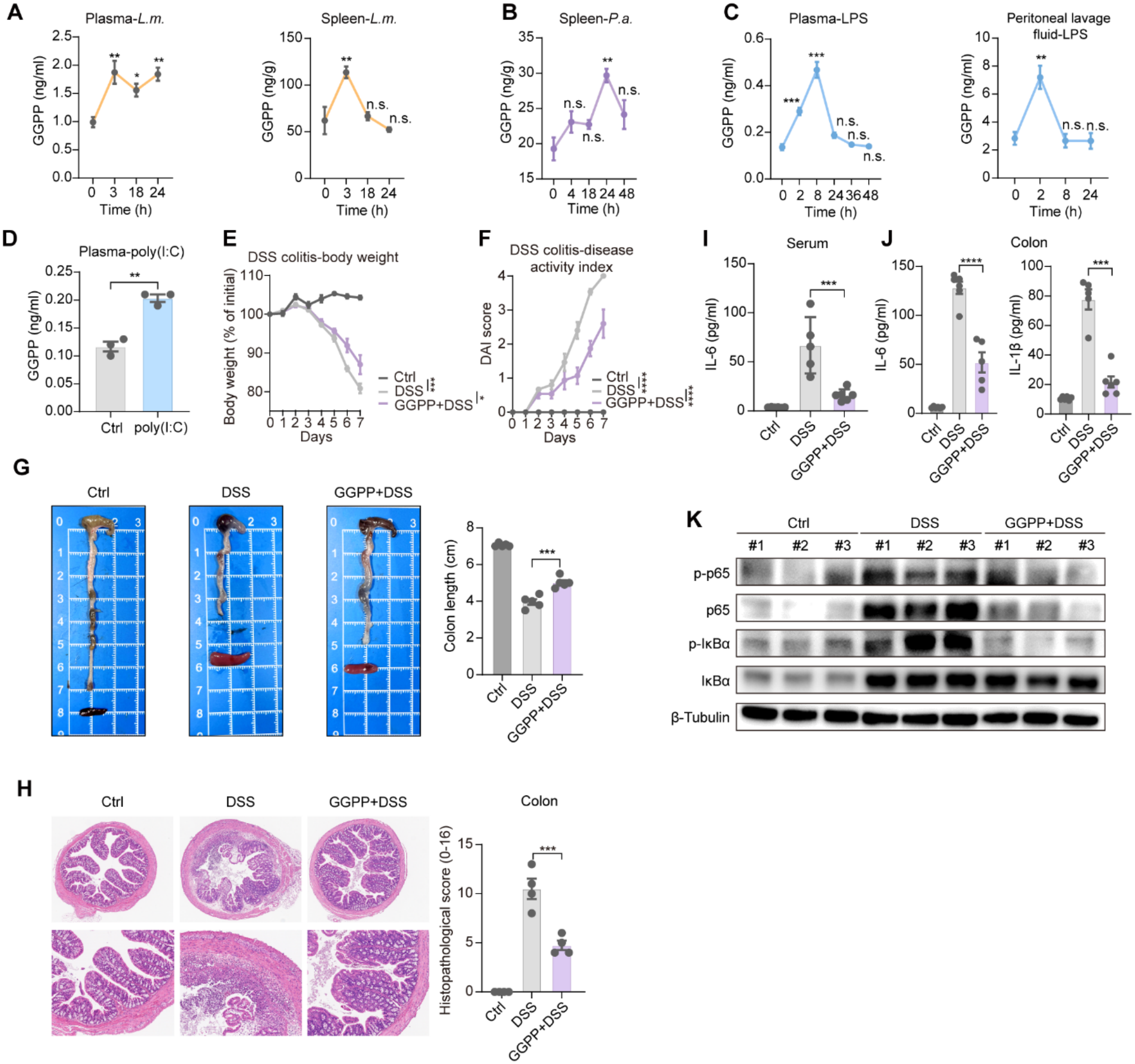
Endogenous GGPP increases during innate activation, and GGPP supplementation attenuates inflammatory injury. **(A−D)** GGPP concentrations at the indicated time after innate immune activation in mice. GGPP was measured in plasma and spleen after Listeria monocytogenes infection (**A**, n = 3 mice per group), in spleen after Pseudomonas aeruginosa infection (**B**, n = 4 mice per group), in plasma and peritoneal lavage fluid after intraperitoneal LPS administration (**C**, n = 4−5 mice per group), and in plasma after intratracheal poly(I:C) administration (**D**, n = 3 mice per group). **(E and F)** Body weight **(E)** and disease activity index (DAI) **(F)** in mice with dextran sulfate sodium (DSS)-induced colitis treated with GGPP (n = 5 mice per group). A previous study using GGOH in DSS-induced colitis attributed its protective effect to enhanced regulatory T cell differentiation^27^. **(G)** Representative colons (left) and colon lengths (right) from control mice and mice with dextran sulfate sodium (DSS)-induced colitis treated with or without GGPP (n = 5 mice per group). **(H)** Representative H&E-stained colon sections (left) and histopathology scores (right) from the groups in **(G)** (n = 4 mice per group). **(I)** Serum IL-6 concentrations measured by ELISA (n = 5−6 mice per group). **(J)** IL-6 and IL-1β concentrations in colon tissue measured by ELISA (n = 5−6 mice per group). **(K)** Immunoblot analysis of phosphorylated and total p65 and IκBα in colon tissue (n = 3 mice per group); β-Tubulin served as a loading control. Data are mean ± SEM. *p* values were determined with one-way ANOVA [(A) to (C) and (G) to (J)] or unpaired Student’s t test (D) or two-way ANOVA [(E) and (F)]. ns, not significant; \**p* < 0.05; \*\**p* < 0.01; \*\*\**p* < 0.001; \*\*\*\**p* < 0.0001.

GGPP supplementation provided a further test of its capacity to restrain inflammatory injury. Previous work showed that GGOH ameliorated DSS-induced colitis and promoted Treg differentiation through increased IL-2–STAT5 signaling^27^. In our experiments, oral GGPP attenuated weight loss and disease activity, preserved colon length and reduced mucosal damage in DSS-treated mice **(Figures 5E–5H)**. These improvements were accompanied by lower serum IL-6 and colonic inflammatory cytokines and reduced NF-κB activation **(Figures 5I–5K)**.

The combination of increased inflammatory cytokine production and retained macrophage phagocytosis suggested that MVAi could strengthen antibacterial defense. In mice infected with *L. monocytogenes*, pretreatment with simvastatin or zoledronate prolonged survival and reduced bacterial burdens in the liver and spleen **(Figures 6A, 6B, S3A and S3B)**. Both drugs also improved protection against *P. aeruginosa* infection **(Figure S3C)**. Neither compound inhibited bacterial growth in culture under the conditions tested **(Figures S3D and S3E)**, whereas MVAi-treated BMDMs contained fewer viable intracellular *Listeria* than control macrophages **(Figure 6C)**. These findings support a host-mediated contribution to the antibacterial effect of MVAi.

**Figure 6.**
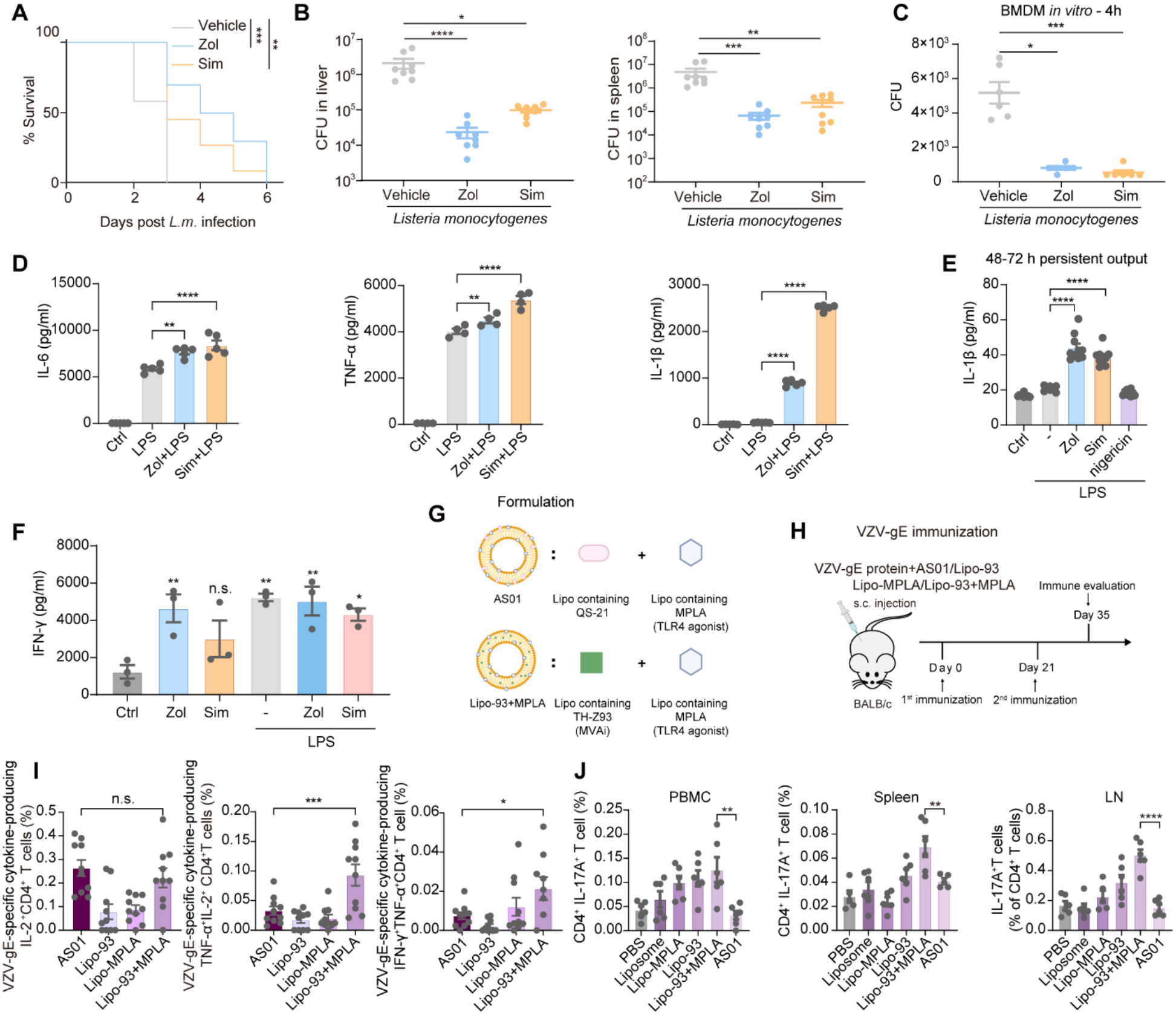
Mevalonate-pathway inhibition strengthens antibacterial defense and supports combination-adjuvant immune response. **(A)** Survival of C57BL/6 mice given zoledronate (Zol, 2 mg/kg) or simvastatin (Sim, 5 mg/kg) intraperitoneally 3 h before intravenous infection with *Listeria monocytogenes* (n = 12 mice per group). **(B)** *Listeria monocytogenes* burdens in the liver (left) and spleen (right) 8 h after infection in mice pretreated as in **(A)** (n = 8 mice per group). **(C)** Intracellular *Listeria monocytogenes* burdens in BMDMs pretreated with Zol (20 μM) or Sim (3 μM) for 18 h and infected at a multiplicity of infection (MOI) of 5. CFU were quantified 4 h after infection (n = 6 per group). **(D)** IL-1β, TNF-α, and IL-6 concentrations in bone marrow-derived dendritic cells (BMDCs) supernatants after treatment with Zol (5 μM) or Sim (1 μM) for 18 h, followed by LPS stimulation (30 ng/ml) for 24 h. Cytokines were measured by ELISA (n = 4−5 per group). **(E)** Continued cytokine release (48−72 h). BMDCs were treated with Zol (5 μM) or Sim (1 μM) for 18 h followed by LPS stimulation (30 ng/ml) or with LPS (100 ng/ml) for 8 h followed by nigericin (1 μM). Culture medium was replaced at 48 h, and IL-1β newly released into the fresh medium during the subsequent 24 h was measured by ELISA (n = 10 per group). **(F)** Antigen presentation by BMDCs treated with MVAi (Zol, 3 μM; or Sim, 1 μM), with or without LPS (200 ng/ml, 24 h). IFN-γ release from OT-II CD4⁺ T cells after presentation of ovalbumin (100 μg/ml) was measured by ELISA (n = 3 per group). **(G)** Schematic of liposomal adjuvant formulations comparing a laboratory-prepared AS01-like QS-21/MPLA-containing liposomes with TH-Z93/MPLA-containing liposomes. **(H)** Immunization scheme using varicella zoster virus glycoprotein E (VZV-gE, 5 μg per mouse) formulated with the indicated adjuvants. **(I)** Antigen-specific T-cell activation responses in spleen from immunized mice were assessed by flow cytometry on day 35 (n = 9−10 mice per group). Mice were immunized as in **(H)**. **(J)** Th17 responses in PBMCs, spleen and lymph node (LN) from immunized mice were assessed by flow cytometry on day 56 (n = 5−6 mice per group). Mice were immunized as in **Figure S3F**. Data are mean ± SEM. Data are representative of three [(D) and (E)] independent experiments. *p* values were determined with Log-rank (Mantel-Cox) test (A) or one-way ANOVA [(B) to (F), (I) and (J)]; ns, not significant; \**p* < 0.05; \*\**p* < 0.01; \*\*\**p* < 0.001; \*\*\*\**p* < 0.0001.

The effects of MVAi also extended to dendritic cells. In bone marrow-derived dendritic cells (BMDCs), MVAi increased LPS-induced IL-1β, TNF-α and IL-6 **(Figure 6D)**, and IL-1β release continued after medium replacement **(Figure 6E)**. BMDC cultures treated with MVAi plus LPS retained the capacity to stimulate IFN-γ production by ovalbumin-specific OT-II CD4⁺ T cells **(Figure 6F)**. Thus, enhanced and sustained inflammatory activity coexisted with the capacity to support antigen-specific T-cell activation.

Our previous work established mevalonate-pathway inhibition as an adjuvant strategy by slowing antigen degradation and prolonging antigen retention and presentation^25^. The present findings revealed a complementary activity: MVAi increased and extended the inflammatory response elicited by a PRR agonist. Together, these two properties provided the rationale for incorporating metabolic modulation into a combination adjuvant. AS01 combines the TLR4 agonist monophosphoryl lipid A (MPLA) with QS-21, a plant-derived saponin, in liposomes^28^. We paired MPLA with TH-Z93, a synthetic, lipophilic zoledronate analogue, and co-encapsulated both compounds in liposomes **(Figure 6G)**. This design coupled defined TLR4 stimulation to local co-delivery of a mevalonate-pathway inhibitor.

In mice immunized with varicella-zoster virus glycoprotein E, TH-Z93/MPLA liposomes elicited antigen-specific CD4⁺ T-cell cytokine responses (**Figures 6H and 6I**). In the ovalbumin model, the formulation elicited antibody responses and IL-2 ELISpot responses comparable in magnitude to those induced by a laboratory-prepared AS01-like formulation (**Figures S3F–S3H**). Vaccination also enhanced Th17 responses (**Figure 6J**), indicating that the formulation supported this additional arm of cellular immunity. The Th17 response was consistent with the IL-1β- and IL-6-rich inflammatory environment generated by MVAi, although its cytokine requirements were not tested directly.

Nonsterol mevalonate metabolism therefore regulates inflammatory strength and persistence and can be targeted to enhance protective immunity or limit inflammatory injury.

## DISCUSSION

Our findings show that nonsterol mevalonate metabolism restrains the inflammasome response across its full course. MVAi enhanced NF-κB-dependent priming through several nonsterol processes, increasing inflammatory cytokine production and the supply of pro-IL-1β. It also enabled Pyrin-dependent caspase-1 activation and GSDMD cleavage after LPS stimulation. Yet inflammasome activation did not rapidly eliminate the responding macrophage population: extracellular mature IL-1β continued to accumulate through a largely GSDMD-independent process while cultures retained adherent, phagocytic macrophages. These effects acted in the same direction, increasing cytokine supply, maturation and the period over which cytokine release continued. The mevalonate pathway therefore does not regulate a single inflammasome checkpoint; it supports multiple cellular processes that collectively limit the magnitude and persistence of inflammation.

This integrated control illustrates how innate sensing is conditioned by the metabolic state of the responding cell. LPS provided the microbial stimulus that initiated TLR–NF-κB signaling, whereas limited GGPP availability changed how macrophages responded to that stimulus. It did not substitute for microbial stimulation: it increased priming elicited by LPS while permitting Pyrin activation through the loss of RhoA-dependent restraint. GGPP limitation can therefore alter both the response to an external stimulus and the endogenous cellular state monitored by Pyrin. Previous studies explained these effects mainly through GGTase-I-dependent modification of small GTPases^14,16,17^. Our findings broaden this biochemical basis. Interference with Rab prenylation or PDSS1–PDSS2-linked metabolism also increased LPS-induced cytokine production, and the mitochondrial changes and sensitivity to N-acetylcysteine implicated a redox-sensitive contribution. Upstream pathway inhibition consequently cannot be equated with selective loss of GGTase-I. Instead, the inflammatory response to a given microbial stimulus depends on several cellular constraints maintained by nonsterol mevalonate metabolism. MVAi simultaneously alters multiple metabolite pools and signaling cascades. Although we identified roles for GGTase-I, Rab prenylation, and PDSS1–PDSS2-dependent ubiquinone synthesis, their relative contributions to the overall phenotype remain to be mapped. The experiments do not distinguish the contributions of FPP and GGPP to PDSS1–PDSS2-dependent metabolism, so effects on this branch cannot be attributed exclusively to GGPP limitation.

The most unexpected effect of MVAi emerged after inflammasome activation. Inflammasome biology is conventionally organized around priming and assembly, but GSDMD cleavage does not uniquely determine the subsequent relationship between cytokine release and responder-cell fate. Living macrophages can release IL-1β through sublytic GSDMD pores or through GSDMD-independent routes^7,8^, whereas single-cell analysis of primary human monocytes showed that a small GSDMD-dependent pyroptotic fraction accounted for most extracellular IL-1β after canonical NLRP3 activation^9^. The state produced by MVAi differed from both conventional pyroptosis and GSDMD-dependent hyperactivation. *Gsdmd* deletion suppressed nigericin-induced IL-1β release but did not reduce extracellular IL-1β after MVAi, excluding a small GSDMD-dependent pyroptotic fraction as its principal source under these conditions. GSDMD-N accumulated predominantly away from the plasma membrane, cultures retained adherent, phagocytic macrophages and cytokine release continued after medium replacement. GSDMD cleavage therefore establishes that the pore-forming fragment has been generated, but does not by itself establish its localization, the route of cytokine release or the fate of the responding population. Recovery of protease-protected mature IL-1β in EV-enriched material supports a membrane-enclosed component of release, although the complete GSDMD-independent export route remains to be defined. Metabolic state can therefore regulate not only inflammasome priming and activation, but also how cytokine maturation is translated into extracellular release and loss—or preservation—of responding cells.

The transient rise in GGPP during innate immune activation raises the possibility that inflammation reinforces its own metabolic restraint. There are two therapeutic directions: strengthening GGPP-dependent restraint when inflammation damages tissue, or relaxing it transiently when a defined protective response should be amplified. In colitis, our findings provide a new explanation for the benefit of increasing GGPP availability. Pandit et al.^27^ linked the protective effect of GGOH to IL-2–STAT5-dependent regulatory T-cell differentiation, whereas the accompanying reductions in inflammatory cytokines and NF-κB activation observed here point to the myeloid inflammatory arm as well. Vaccination illustrates how the converse intervention can be applied with spatial and temporal control: pathway inhibition can be coupled to a defined antigen and PRR agonist rather than deployed as systemic immune stimulation. The enhanced Th17 response elicited by TH-Z93/MPLA suggests application to pathogens for which IL-17-dependent immunity is protective, including *Staphylococcus aureus* and *Candida albicans*^29^. Thus, the translational opportunity lies in adjusting GGPP-dependent restraint to immune context—reinforcing it to contain tissue-damaging inflammation and relaxing it alongside a defined stimulus to strengthen protective immunity. Likewise, the increase in GGPP during infection and innate immune stimulation is consistent with feedback restraint, but its cellular source and causal requirement for limiting or resolving inflammation remain to be established.

## ACKNOWLEDGMENTS

We thank Feng Shao for *Mefv*^⁻/⁻^ and *Gsdmd* ^⁻/⁻^ mice. We thank Wanli Liu, Zhengfan Jiang and Feng Shao for insightful discussions and critical feedback at various stages of this work. We thank Weihua Wang in Center of Pharmaceutical Technology, Tsinghua University, and Xueying Wang in Technology Center for Protein Science, Tsinghua University, for LC–MS technique support. During preparation of this manuscript, the authors used AI tools to assist with language editing. These tools were not used to generate or analyze data, create figures, or draw scientific conclusions. The authors reviewed and verified all AI-assisted text and take full responsibility for the manuscript. This work was supported by the National Key Research and Development Program of China (grant numbers 2021YFC2302604, 2023YFC2306202), the National Natural Science Foundation of China (grant numbers 32530039, 82350109, 32601206). Additional support was provided by the Tsinghua-Peking Center for Life Sciences, the Beijing Frontier Research Center for Biological Structure, and the Postdoctoral Fellowship Program of the China Postdoctoral Science Foundation (grant numbers 2025T180735, 2024M751731).

## AUTHOR CONTRIBUTIONS

Y.Z. conceived the study and designed the research. Y.C. led the NF-κB, inflammasome and vaccine-adjuvant studies. K.F. led the *in vitro* and *in vivo* infection, inflammatory disease and therapeutic-response studies. M.W. led the GSDMD and EV-associated IL-1β secretion studies. G.J., N.C., Y.Y. and J.X. contributed to mouse infection and inflammation experiments. M.W., Y.C., K.F. and G.J. contributed to NF-κB and inflammasome experiments. Y.C., K.F., X.L., Y.X., J.Z., S.L. and J.L. performed immunization and vaccine-adjuvant studies. Q.Z. and X.C. synthesized GGPP-related compounds and contributed to formulation development. X.H. provided supervision and conceptual input. Y.Z., Y.C., K.F., M.W. and X.M. wrote the manuscript, with editing by Y.S. and E.O. All authors discussed the results and approved the manuscript.

## DATA AVAILABILITY

All data supporting the findings in this study are provided in the main text and supplementary materials.

---

**Supplementary Fig. S1.**
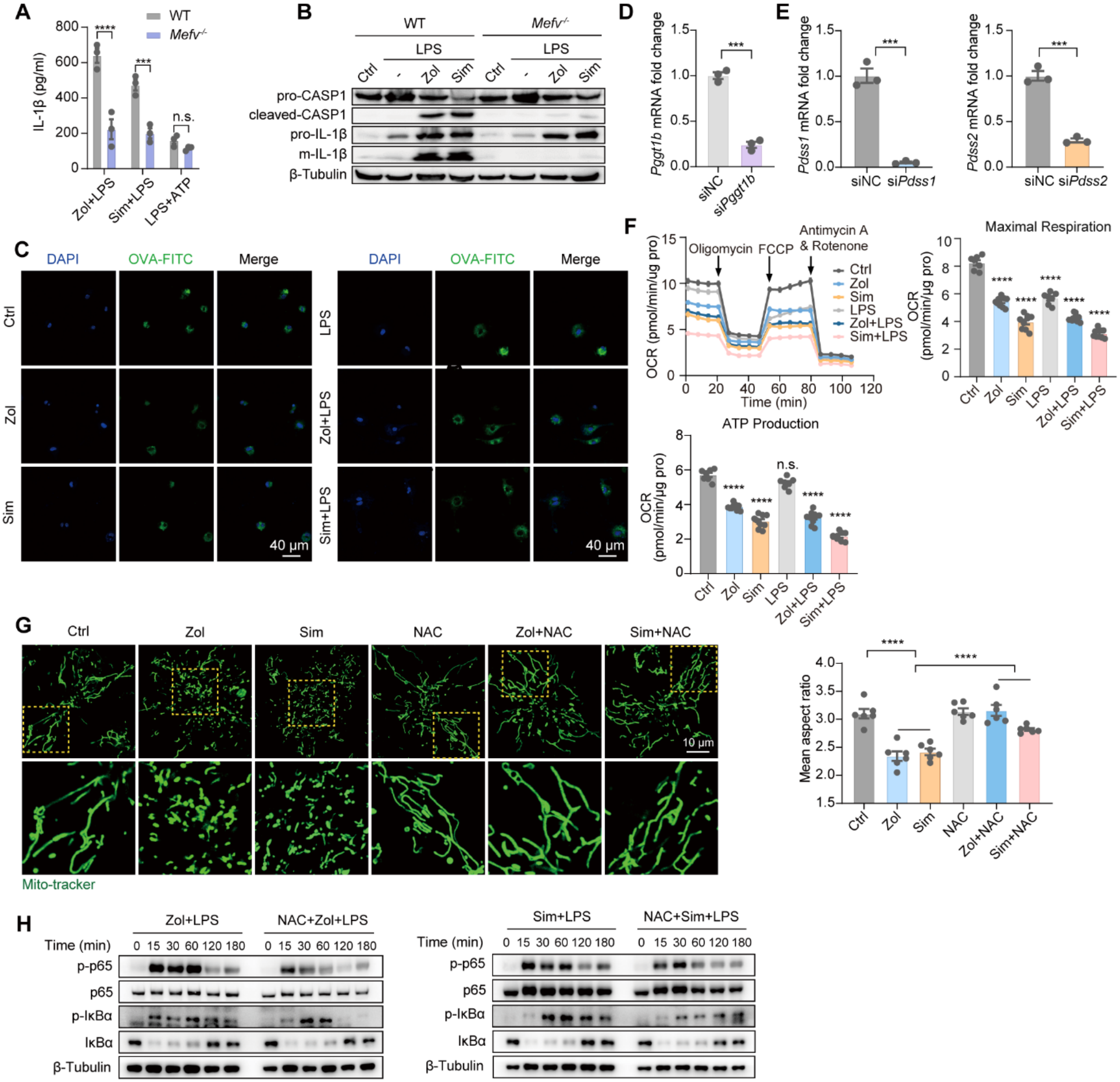
GGPP limitation engages pyrin and mitochondrial stress to sustain inflammatory signaling. **(A)** IL-1β concentrations in supernatants of WT or *Mefv^⁻/⁻^* BMDMs treated with LPS (200 ng/ml, 6 h), followed by ATP (5 mM, 1 h), or MVAi + LPS, as measured by ELISA (n = 3 per group). **(B)** Immunoblot analysis of pro- and cleaved caspase-1 and pro- and mature IL-1β in WT and *Mefv*^⁻/⁻^ BMDMs cell lysates (β-Tubulin) and culture supernatants treated with LPS alone or MVAi + LPS. **(C)** Representative confocal images of OVA-FITC uptake by BMDMs treated with MVAi, LPS, or MVAi + LPS. Cells were incubated with OVA-FITC (5 μg/ml) for 15 min. Scale bars, 40 μm. **(D)** *Pggt1b* knockdown efficiency in BMDMs following transfection with the corresponding siRNA (n = 3 per group). **(E)** *Pdss1* and *Pdss2* knockdown efficiency in BMDMs following transfection with the corresponding siRNAs (n = 3 per group). **(F)** Oxygen consumption rate (OCR) traces and derived ATP-linked respiration and maximal respiration in BMDMs treated with MVAi, LPS, or the indicated combinations, measured using a Seahorse XFe96 extracellular flux analyzer (n = 7−10 per group). **(G)** Representative confocal images of MitoTracker-stained mitochondria in BMDMs treated with Zol (5 μM) or Sim (2 μM), with or without NAC as in Figure 2K. Boxed regions are enlarged below; mitochondrial morphology was quantified by mean aspect ratio (n = 6 per group). Scale bar, 10 μm. **(H)** Immunoblot analysis of phosphorylated and total p65 and IκBα in BMDMs treated with MVAi, with or without NAC as in Figure 2K, and stimulated with LPS for the indicated times. Unless otherwise indicated, MVAi + LPS denotes treatment with Zol (10 μM) or Sim (2.5 μM) for 18 h, followed by LPS (200 ng/ml) for 24 h. Data are mean ± SEM. Data are representative of three [(D), (E) and (H)] independent experiments. *p* values were determined with one-way ANOVA [(F) and (G)] or two-way analysis of variance (ANOVA) (A) or unpaired Student’s t test [(D) and (E)]. ns, not significant; \**p* < 0.05; \*\**p* < 0.01; \*\*\**p* < 0.001; \*\*\*\**p* < 0.0001.

**Supplementary Fig. S2.**
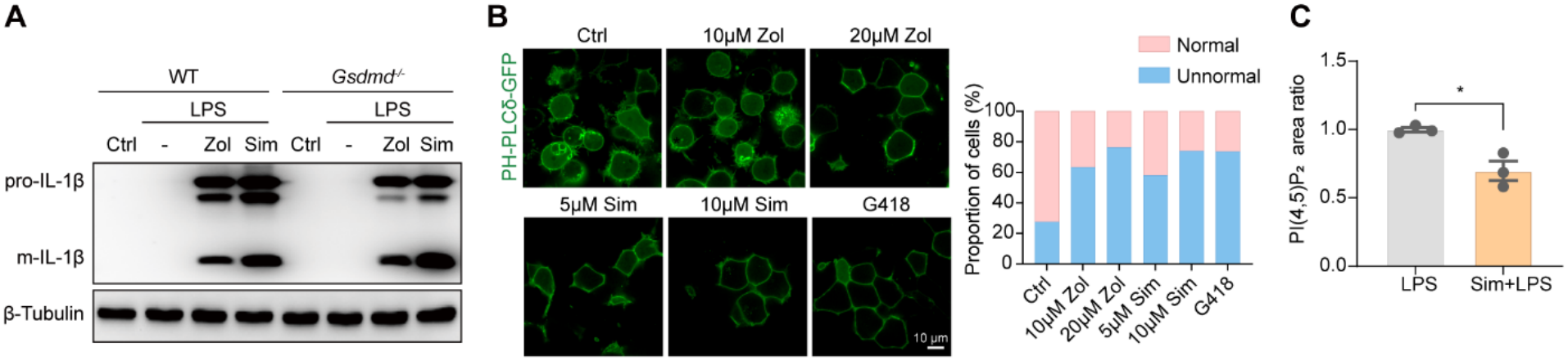
GGPP limitation reduces plasma-membrane PI(4,5)P2 and supports GSDMD-independent IL-1β release. **(A)** Immunoblot analysis of pro-IL-1β and mature IL-1β (m-IL-1β) in cell lysates (β-Tubulin) and culture supernatants of WT and *Gsdmd*^⁻/⁻^ BMDMs treated with MVAi + LPS. **(B)** Representative confocal images (left) showing plasma membrane distribution of PI(4,5)P2 in 293T cells expressing PH-PLCδ-GFP following treatment with MVAi (Zol or Sim at indicated concentrations) or G418 (as in Figure 3D). Cells were classified as showing preserved (normal) or reduced (unnormal) peripheral membrane enrichment of PH-PLCδ-GFP (right); at least 150 cells were analyzed per group. Scale bars, 10 μm. **(C)** Relative PI(4,5)P2 abundance in BMDMs treated with LPS or Sim + LPS measured by LC-MS and presented as relative PI(4,5)P2 area ratio (n = 3 per group). Unless otherwise indicated, MVAi + LPS denotes treatment with Zol (10 μM) or Sim (2.5 μM) for 18 h, followed by LPS (200 ng/ml) for 24 h. Data are mean ± SEM. Data are representative of three (A) independent experiments. *p* values were determined with unpaired Student’s t test (C). ns, not significant; \**p* < 0.05; \*\**p* < 0.01; \*\*\**p* < 0.001; \*\*\*\**p* < 0.0001.

**Supplementary Fig. S3.**
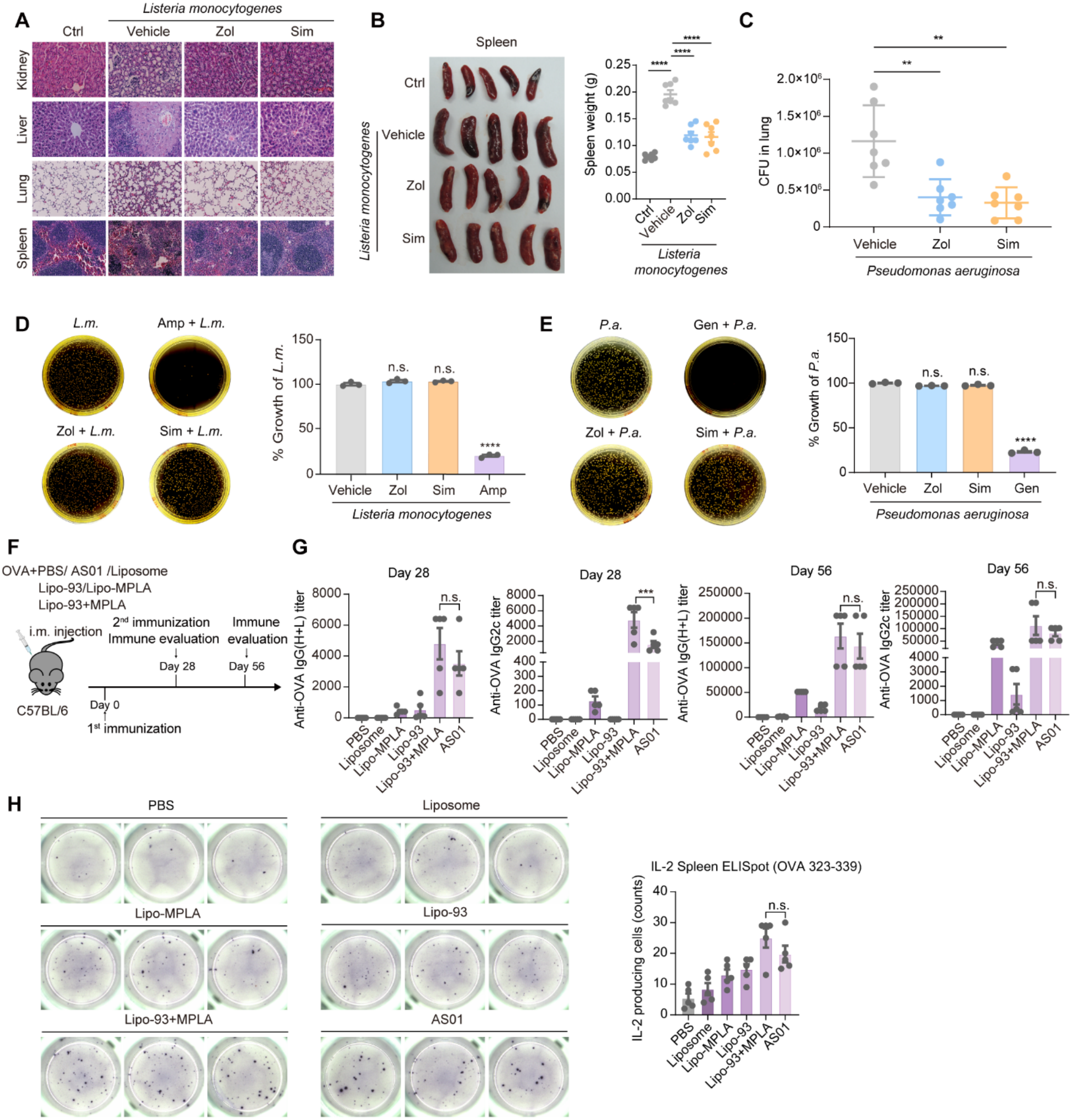
Mevalonate-pathway inhibition enhances antibacterial host defense without direct antibacterial activity and supports vaccine immunogenicity. **(A)** Representative hematoxylin and eosin (H&E)-stained sections of kidney, liver, lung, and spleen from uninfected control mice and *Listeria monocytogenes*-infected C57BL/6 mice treated as in Figure 6A. **(B)** Representative spleens (left) and spleen weights (right) from *Listeria monocytogenes* -infected C57BL/6 mice pretreated with MVAi as in Figure 6A (n = 7 mice per group). **(C)** Lung bacterial burdens in C57BL/6 mice infected with *Pseudomonas aeruginosa* and pretreated with MVAi (n = 7 mice per group). **(D and E)** Growth of *Listeria monocytogenes* **(D)** or *Pseudomonas aeruginosa* **(E)** in the presence of Zol (100 μM), Sim (50 μM), or the indicated antibiotic control. Representative culture plates (left) and quantified growth relative to vehicle (right) are shown (n = 3 per group). Ampicillin (Amp, 10 μg/ml) and gentamicin (Gen, 10 μg/ml) served as positive controls in **(D)** and **(E)**, respectively. **(F)** Schematic diagram of vaccination using OVA (5 μg/mouse) formulated with various vaccine adjuvants. **(G)** Serum anti-OVA IgG (H+L) and IgG2c endpoint titers on days 28 and 56 (n = 5 mice per group). Mice were immunized as in **(F)**. **(H)** IL-2 ELISpot assay results from spleens of immunized mice at day 56 (n = 5 mice per group). Representative image (left) and statistical graph (right) are shown. Mice were immunized as in **(F)**. Data are mean ± SEM. *p* values were determined with one-way ANOVA [(B) to (E), (G) and (H)]. ns, not significant; \**p* < 0.05; \*\**p* < 0.01; \*\*\**p* < 0.001; \*\*\*\**p* < 0.0001.

## MATERIALS AND METHODS

### Mice

C57BL/6, BALB/c, and BALB/c nude mice were obtained from Vital River (China). Genetically modified mice used in this study included *Mefv*^⁻/⁻^ and *Gsdmd* ^⁻/⁻^ mice, all on a C57BL/6 background, generously provided by external scientists. *LysM-cre Ggps1^flox/flox^* animals were generated by crossing *Ggps1^flox/flox^* mice (B6; 29-GGPS1^tm1MARC^, Model Animal Research Center of Nanjing University, China) with *LysM-cre* mice (B6.129P2-*Lyz2*^*tm1(cre) Ifo*^/J, Jackson Laboratory). All experiments were conducted in facilities licensed by the Science and Technology Commission of Beijing Municipality (SYXK-2014-0024) and accredited by the Association for Assessment and Accreditation of Laboratory Animal Care International (AAALAC). Experimental protocols were approved by the Institutional Animal Care and Use Committee (IACUC) of Tsinghua University.

### Cell lines

THP-1 cells were cultured in RPMI 1640 medium (Gibco) supplemented with 10% heat-inactivated fetal bovine serum (FBS, BioInd) and 1% penicillin/streptomycin (Beyotime). 293T and U2OS cells were cultured in DMEM (Gibco) supplemented with 10% heat-inactivated FBS and 1% penicillin-streptomycin at 37 ℃ and 5% CO2. All cell lines were purchased from ATCC or generously provided by colleagues.

### Primary cells

Bone marrow-derived dendritic cells (BMDCs) were generated from C57BL/6 mice bone marrow cultured in RPMI 1640 supplemented with 10% heat-inactivated FBS, 1% penicillin/streptomycin, 20 ng/ml IL-4 (PeproTech), and 20 ng/ml GM-CSF (PeproTech) at 37 ℃, 5% CO2. Non-adherent cells were collected on day 7 and used immediately. BMDC purity (>90% CD11c^+^) was confirmed by flow cytometry (PE-anti-CD11c, BioLegend).

Bone marrow-derived macrophages (BMDMs) were generated as described previously^31^. C57BL/6 mice bone marrow cells were cultured for 5–7 days in DMEM supplemented with 20% L929 cell-conditioned medium, 10% heat-inactivated FBS, and 1% penicillin-streptomycin. Adherent cells were harvested on day 5, re-seeded in complete DMEM containing 10% heat-inactivated FBS, and 1% penicillin-streptomycin overnight before experiments.

## METHOD DETAILS

### Reagents

Simvastatin (Cat #38956), lipopolysaccharide (LPS; Cat #L2880), rotenone (Cat #R8875), FCCP (Cat #C2920), ovalbumin (OVA; Cat #A5378), N-acetyl-L-cysteine (NAC, Cat #A7250), monophosphoryl lipid A (MPLA, Cat #699800P), OPD (Cat #P9187), Triton X-100 (Cat #T8787) were from Sigma. Nigericin (Cat #tlrl-nig), ATP (Cat #tlrl-atpl), Pam3CSK4 (Cat #tlrl-pms), zymosan (Cat #tlrl-zyn), imiquimod (Cat #tlrl-imqs), CpG ODN1826 (Cat #tlrl-1826-1), MDP (Cat #tlrl-mdp), poly(I:C) HMW (Cat #tlrl-pic) were from InvivoGen. Zoledronate (Cat #16172B) was from Adamas. Coenzyme Q10 (Cat #N0111), GGTI298 (Cat #HY-100876), 3-PEHPC (Cat #HY-16011), poly(I:C) (Cat #HY-107202), PMA (Cat #HY-18739), Ionomycin (Cat #HY-13434) and QS-21 (Cat #HY-101092) were from MedChemExpress. Geranylgeraniol (GGOH, Cat #1026898) was from Leyan. Antimycin (Cat #ab141904), oligomycin (Cat #ab141829) were from Abcam. TH-Z93^25^, BPH-652^32^ and GGPP^33^ were prepared and characterized as reported. Ampicillin (Cat #A8180), gentamicin solution (Cat #L1312-1) were from Solarbio. Wheat germ agglutinin (WGA; Cat #W6748) was from Thermo Fisher Scientific. Proteinase K (Cat #ST535-100mg) was from Beyotime.

Antibodies: p-p65 (Cell Signaling Technology, Cat #3033S); p65 (Cell Signaling Technology, Cat #8242); p-IκBα (Cell Signaling Technology, Cat #2859); IκBα (Cell Signaling Technology, Cat #4814); Flotillin-2 (Cell Signaling Technology, Cat #3436); β-Tubulin (Tianjin Sungene Biotech, Cat #KM9003); caspase-1 (Adipogen, Cat #AG-20B-0042); IL-1β (R&D Systems, Cat #AF-401-NA); Na^+^/K^+^-ATPase (Abcam, Cat #ab76020); CD63 (Abcam, Cat #ab217345); GSDMD (Abcam, Cat #ab209845); GSDMD-N (Abcam, Cat #ab215203); Alix (Abcam, Cat #ab186429); CD9 (Abcam, Cat #ab92726); HRP-labeled goat anti-mouse IgG (H+L) (Southern Biotech, Cat #1036-05); HRP-labeled goat anti-mouse IgG2c (Southern Biotech, Cat #1078-05); APC anti-mouse CD4 (BioLegend, Cat #100412); Brilliant Violet 605 anti-mouse IFN-γ (BioLegend, Cat #505839); PE anti-mouse IL-2 (BioLegend, Cat #503808); APC/Cyanine7 anti-mouse TNF-α (BioLegend, Cat #506343); PE anti-mouse CD11c (BioLegend, Cat #117308); Purified anti-mouse CD16/32 (BioLegend, Cat #101302); eBioscience fixable viability dye eFluor 506 (Invitrogen, Cat #65-0866-14); PE/Cyanine7 anti-mouse IL-17A (BioLegend, Cat #506922).

### RNA extraction and quantitative PCR

Cells were lysed with TRIzol (Yeasen), and total RNA was extracted according to the manufacturer’s instructions. cDNA was synthesized through reverse transcription. qPCR was performed on a CFX-384 (Bio-Rad) using SYBR Green master mix (Yeasen). Expression was normalized to *Gapdh* and calculated by the 2^−ΔΔCt^ method. Primer sequences are listed in Table S1.

### Cytokine detection

BMDMs or BMDCs (5×10^5^/ml; 96-well plates) were treated as indicated, and cell supernatants were collected for cytokine analysis.

IL-6, TNF-α, IL-1β (Invitrogen) and IFN-γ (eBioscience) were quantified by ELISA according to manufacturers’ protocols. IFN-β was measured using the IFN-β bioluminescent ELISA kit (InvivoGen).

### Western blotting

Supernatant proteins were precipitated with methanol/chloroform. Lysate proteins were isolated using strong RIPA lysis buffer (Beyotime). Membrane and cytosolic proteins were separated using the Mem-PER™ Plus Membrane Protein Extraction Kit (Thermo Fisher Scientific). Collected proteins were electrophoresed on an 8–12% SDS-polyacrylamide gel and transferred to a polyvinylidene difluoride (PVDF) membrane (Millipore). Membranes were blocked with 5% skimmed milk in PBS containing 0.1% Tween 20 (PBST) for 1 h at room temperature, followed by incubation with primary antibodies at 4℃ overnight. The reactivity was determined using HRP-conjugated secondary antibodies (Beyotime) and developed with BeyoECL Plus (Beyotime). Protein bands were detected using a Tanon-5200 Chemiluminescent Imaging System (Tanon).

### siRNA transfection

The siRNA knockdown was performed using CALNP™ RNAi in vitro (D-Nano Therapeutics, DN001-10) following the manufacturer’s instructions. Two siRNAs were used to knock down each gene in the experiment. The non-specific siRNA control was purchased from Genepharma. After 72 h of treatment, cells were collected and the knockdown efficiency was detected by qPCR.

### Isolation of EV-enriched fractions

EV-enriched fractions were isolated as described below. The term ‘EV-enriched fractions’ is used to avoid assigning a specific vesicle subtype without further characterization, consistent with MISEV2023 terminology^26^. EV-depleted medium was prepared by ultracentrifuging FBS at 100,000 × g for 15 h (4 ℃). EV-enriched fractions from culture supernatants were isolated with Total Exosome Isolation Reagent (Invitrogen). The obtained EV-enriched fractions were resuspended in PBS, and Triton X-100 was added to a final concentration of 0.5%. After incubation on ice for 30 min, PMSF was added to a final concentration of 10 mM, followed by the addition of an equal volume of 2× SDS-PAGE loading buffer. Then, Western blot analysis was performed.

### Nanoparticle tracking analysis

Freshly isolated extracellular vesicle (EV)-enriched fractions were maintained at 4 ℃ or on ice and analyzed without freezing. The sample chamber of a NanoSight LM14 instrument was flushed with PBS using a 1-mL syringe until no detectable particles remained in the field of view. Approximately 300 μl of each sample was loaded into the chamber and diluted with PBS, when necessary, to obtain a particle concentration of approximately 1 × 10^9^ particles/ml. Particle concentration was measured in at least three independent fields of view per sample, and the mean value was used for subsequent analyses.

### Proteinase K protection assay

Freshly isolated EV-enriched fractions were maintained at 4 ℃ or on ice and analyzed without freezing. Each preparation was divided into 13 equal aliquots. One aliquot was left untreated, six aliquots were incubated with proteinase K at final concentrations of 5, 10, 15, 20, 30, or 50 μg/ml, and the remaining six aliquots were treated with the corresponding concentrations of proteinase K in the presence of 0.5% Triton X-100. Samples were incubated on ice for 30 min, after which proteolysis was terminated by adding phenylmethylsulfonyl fluoride (PMSF) to a final concentration of 10 mM. An equal volume of 2×SDS-PAGE sample buffer was subsequently added, and the samples were analyzed by immunoblotting.

### LDH release assay

Five-fold–diluted culture supernatants from BMDMs were analyzed using the Non-Radioactive Cytotoxicity Assay (Promega) according to the manufacturer’s instructions.

### Antigen presentation

BMDCs (5 × 10^5^ cells/ml) were treated with zoledronate (3 μM) or simvastatin (1 μM) for 18 h and stimulated with LPS (200 ng/ml, 24 h). Cells were co-cultured with 2.5×10^6^/ml OT-II CD4⁺ T cells ± OVA (100 μg/ml) in 96-well plates. After 3 days, IFN-γ was measured by ELISA (eBioscience).

### Immunofluorescence microscopy

For immunofluorescence staining, BMDMs, BMDCs or THP-1 cells were cultured on glass-bottom dishes (Cellvis) or coverslips (Biosharp, BS-14-RC), treated as described above, and then fixed with 4% paraformaldehyde (15 min, room temperature), permeabilized with 0.1% Triton X-100 in PBS (5 min), and blocked with 10% goat serum (1 h). Primary antibodies were applied in 3% BSA containing 0.25% Tween-20 overnight at 4 ℃, followed by Alexa Fluor–conjugated secondary antibodies (Thermo Fisher Scientific) for 2 h at room temperature. Nuclei were counterstained with DAPI.

Images were acquired using Zeiss LSM710 or LSM980 Airyscan2 confocal microscopes equipped with a 63× objective (NA 1.45). Image processing and quantitative analysis were performed using ZEN software (Zeiss) and ImageJ.

### Cell morphology microscopy

BMDMs (5 × 10^5^ cells/ml; Cellvis confocal dishes) were treated as follows: Cells were treated with zoledronate (10 μM) or simvastatin (2.5 μM) for 18 h and then stimulated with 200 ng/ml LPS for 24 h. Positive controls included treatment with LPS+ATP (or nigericin): cells were treated with 200 ng/ml LPS for 8 h, followed by 5 mM ATP for 1 h or 10 μM nigericin for 16 h. Samples were pre-fixed in 1:1 DMEM:2.5% glutaraldehyde (5 min), then fixed in 2.5% glutaraldehyde (30 min, RT), dehydrated through ethanol gradients, critical-point dried, sputter-coated with 10 nm Au, and imaged on a SU8600 scanning electron microscope.

### Visualization of PI(4,5)P2 using PH-PLCδ-GFP

Cells were seeded in 35 mm glass-bottom dishes (Cellvis). Two hours before transfection, the original medium was aspirated and replaced with fresh medium. Transfection complexes were prepared in Opti-MEM, with PH-PLCδ-GFP plasmid (2 μg; Addgene, Cat #35142) and DNA transfection reagent (2 μl; Neofect, Cat #TF201201) added to each well. After mixing, the mixture was incubated at room temperature for 20 min, and then added dropwise to cell culture dishes. After 12 h, the cells were treated with the indicated concentrations of Zol, Sim, and 10 mM G418 for 24 h, followed by visualization using a living cell confocal microscope (Zeiss LSM710) or a total internal reflection fluorescence microscope (Olympus IX83).

### Macrophage phagocytosis

BMDMs (1 × 10^6^ cells/ml; Cellvis confocal dishes) were treated with zoledronate (10 μM) or simvastatin (2.5 μM) for 18 h, followed by LPS (200 ng/ml, 24 h). Cells were incubated with OVA-FITC (5 μg/ml; Solarbio) for 15 min, mounted with DAPI-Fluoromount-G (SouthernBiotech), and imaged (Zeiss LSM710).

### Mitochondria confocal microscopy

BMDMs and U2OS cells (2 × 10^6^ cells/ml; Cellvis confocal dishes) were treated with simvastatin (2 μM), zoledronate (5 μM), GGOH (50 μM), NAC (30 mM; preincubation at 10 mM for 5 h), or combinations for 12 h. Cells were stained with MitoTracker Green FM (200 nM; Invitrogen, M7514) and LysoTracker Deep Red (200 nM) in pre-warmed serum-free DMEM for 30 min (37 ℃, 5% CO₂), washed, and imaged on Zeiss LSM980 Airyscan2 (63×, NA 1.45). ZEN Blue 3.1 was used for analysis.

### Mitochondrial stress test

BMDMs were seeded in Seahorse XFe96 plates and treated with zoledronate (10 μM) or simvastatin (2.5 μM) for 18 h, then LPS (200 ng/ml) for 20 h. Cells were switched to Seahorse XF Base Medium (4 mM L-glutamine, 25 mM glucose, 1 mM sodium pyruvate; pH 7.42) for 1 h before assay. OCR was measured on the Seahorse XFe96 with sequential injections of oligomycin (2 μM), FCCP (1 μM), and antimycin A/rotenone (1 μM each).

### Quantification of mitochondrial coenzyme Q10 (CoQ10)

THP-1 cells (2 × 10^7^ per 10-cm dish) were treated with zoledronate (10 μM) or simvastatin (2.5 μM) for 24 h, after which mitochondria were isolated using a Mitochondria Isolation Kit for Cultured Cells (MCE, HY-K1060) according to the manufacturer’s instructions.

Isolated mitochondrial pellets were extracted in 500 μl isopropanol: acetonitrile (1:4, v/v) with vortex and sonication, followed by centrifugation (13,000 rpm, 15 min, 4 ℃). Supernatants were collected, vacuum-dried, and reconstituted for analysis. Protein pellets were dissolved in 0.1 M KOH and quantified using a DS-11+ spectrophotometer (DeNovix). CoQ10 levels were measured by LC–MS/MS and normalized to total protein content.

Samples were reconstituted in methanol: isopropanol (1:1, v/v) and analyzed by UPLC–MS/MS using an Exion LC UPLC system coupled to a SCIEX 7500 Triple Quad mass spectrometer equipped with an electrospray ionization (ESI) source. Chromatographic separation was performed on an XBridge BEH C8 column (2.1 × 100 mm, 2.5 μm) with mobile phase A (acetonitrile: isopropanol, 1:1, v/v) and mobile phase B (water containing 0.1% formic acid). The column temperature was maintained at 40 ℃ and the autosampler at 8 ℃; the injection volume was 2 μl. Quantification was conducted in multiple reaction monitoring (MRM) mode under both positive and negative ionization conditions. Source parameters were as follows: temperature 400 ℃; curtain gas 40 psi; ion spray voltage ±2500 V; nebulizer gas 35 psi; auxiliary gas 60 psi. CoQ10 was monitored at m/z 864.1 → 197.1 (CE 45 V). Data acquisition and processing were performed using SCIEX OS software (v3.1.6).

### PI(4,5)P2 quantification

BMDMs (2 × 10^7^ cells) were treated with PBS or simvastatin (2.5 μM, 18 h), followed by stimulation with LPS (200 ng/ml, 24 h). Cells were harvested, washed in cold PBS, and subjected to lipid extraction. Cell pellets were resuspended in 500 μl 1 M HCl and extracted with 1 ml chloroform: methanol (1:1, v/v). After vortex, samples were centrifuged at 12,000 × g for 5 min at room temperature to achieve phase separation. The lower organic phase was collected. Extraction was repeated twice, and organic phases were pooled. Combined extracts were washed once with 1 M HCl: methanol (1:1, v/v), centrifuged, and the organic phase was transferred to a fresh tube and dried under nitrogen.

Dried lipids were deacylated using 200 μl methylamine reagent (40% methylamine: water: n-butanol: methanol, 36:8:9:47, v/v/v/v) at 50 ℃ for 45 min, vacuum-dried, and re-extracted with n-butanol: petroleum ether: ethyl formate (200 μl; 20:40:1, v/v/v). The aqueous phase was collected, dried, and resuspended in water for LC–MS/MS analysis. LC–MS/MS was performed on an ACQUITY UPLC H-Class system coupled to a 6500plus QTrap mass spectrometer (AB SCIEX) operated in negative electrospray ionization mode. Lipids were separated on an ACQUITY UPLC BEH C18 column (2.1 × 100 mm, 1.7 μm; Waters) using a gradient of solvent A (5 mM tripropylamine and 3 mM acetic acid in water) and solvent B (methanol) at 200 μl/min over 20 min. PI(4,5)P2 was quantified in multiple reaction monitoring (MRM) mode with the transition m/z 412.9 → 79.0. Ion source parameters were: ion spray voltage −4500 V, source temperature 450 ℃, curtain gas 35 psi, nebulizer and heater gases 50 psi each. Data were acquired and integrated using SCIEX OS version 1.6.

### *In vitro* antibacterial assay

*Listeria monocytogenes* was cultured overnight in BHI; *Pseudomonas aeruginosa* in LB. Cultures were diluted to an OD600 of 0.05, and 100 μl of the diluted bacterial suspension was added to each well. Drug solutions were then added at 100 μl per well to achieve final concentrations of 100 μM zoledronate, 50 μM simvastatin, and 10 μg/ml ampicillin or gentamicin for the positive controls. After incubation at 37 ℃ for 24 h, the OD600 of each well was measured.

### BMDM-mediated antibacterial assay

BMDMs (4 × 10^5^ cells/well; 24-well plates) were treated with simvastatin (3 μM) or zoledronate (20 μM) for 18 h and infected with *Listeria monocytogenes* (MOI = 5). After 30 min, the cells were washed 3 times with PBS and replaced with medium containing 50 μg/ml gentamicin. 1 h later, the medium was replaced with medium containing 10 μg/ml gentamicin. After 3 h of treatment, cells were collected for CFU assay.

### Animal models

#### LPS-induced inflammatory response

Eight-week-old male C57BL/6 mice were intraperitoneally injected (i.p.) with PBS, simvastatin (5 mg/kg) or zoledronate (2 mg/kg). After 3 h, mice were intraperitoneally injected (i.p.) with LPS (0.5 mg/kg). Three hours post-LPS injection, peritoneal lavage fluid was collected and centrifuged at 1400 rpm for 15 min at 4 ℃. The supernatants were harvested, and cytokine levels (IL-6, TNF-α, and IL-1β) were measured by ELISA.

#### Prophylaxis against bacterial infection

Eight-week-old male C57BL/6 mice were administered zoledronate (2 mg/kg), simvastatin (5 mg/kg), or PBS via intraperitoneal injection (i.p.). After 3 h, mice were intravenously injected (i.v.) with *Listeria monocytogenes* (5 × 10^6^ CFU/mouse) or intratracheally instilled with *Pseudomonas aeruginosa* (1 × 10^7^ CFU/mouse). For *Listeria* infection, spleens and livers were collected at 8 h post-infection and homogenized in PBS containing 0.05% Triton X-100. For *Pseudomonas aeruginosa* infection, lungs were harvested at 18 h and homogenized in PBS. Serial dilutions of tissue homogenates were plated on BHI or LB agar, and colony-forming units (CFUs) were enumerated.

#### DSS-induced colitis

Male C57BL/6 mice (8 weeks old) were given 3% (w/v) DSS (MW 36–50 kDa; Yeasen, 60316ES60) in drinking water for 7 days to induce colitis. Starting from disease onset, GGPP (10 mg/kg) or vehicle was administered daily by oral gavage (i.g.). Body weight and rectal bleeding were recorded daily, and the colon was collected for histopathological analysis. Bleeding scores were assessed on a scale of 0−3 (0: normal stool; 1: slightly bloody with soft stool; 2: traces of blood with very soft stool; 3: gross bleeding with diarrhea)^27^. The Disease Activity Index (DAI) was calculated as the mean of three component scores: percentage weight loss (0–4), intestinal bleeding (0–4), and stool consistency (0–4).

#### Histological staining

*Listeria monocytogenes* infection model: The animals were then divided into four groups: a control group, a *Listeria monocytogenes* infection group (Vehicle), a Zol-treated group, and a Sim-treated group. Following pretreatment with PBS, zoledronate (2 mg/kg), or simvastatin (5 mg/kg) for 3 h, mice were intravenously (i.v.) infected with *Listeria monocytogenes*. Three days post-infection, the liver, spleen, lungs, and kidneys were collected from the mice. Fresh tissues were fixed immediately in 4% paraformaldehyde. H&E staining and slide preparation were performed by the Laboratory Animal Resource Center (Tsinghua University) using standard protocols.

DSS-induced colitis model: In an experiment using DSS-induced colitis, the colons were removed from mice, processed, and histological sections were cut in a cross-sectional orientation. Sections were stained with hematoxylin and eosin (H&E). Each parameter was scored from 0−4, and the total histopathological score was calculated as the sum of the four parameters, yielding a maximum score of 16: (0: no damage; 4: severe damage) based on epithelial structure (1−2: structural modification, loss of goblet cells, or both; 3−4: epithelium damage, i.e. missing cells, gaps, complete erosion, or fibrosis), crypt structure (1: minimal gaps between crypts, basal 1/3 damaged, and intact epithelium; 2: inflammatory infiltrate and basal 2/3 damaged; 3: crypt loss and fibrosis; 4: complete crypt and epithelium loss), cellularity (1: mucosal infiltrate; 2: mucosal and submucosal infiltrate; 3: pregranuloma; 4: granuloma or swelling in epithelial layer from crypt), and edema (separation of muscularis mucosa with epithelium, thickness of submucosa, and muscularis externa)^27^.

#### GGPP quantification during infection or inflammation

Male C57BL/6 mice (8 weeks) were intravenously infected (i.v.) via the tail vein with *Listeria monocytogenes* (5 × 10^6^ CFU per mouse), and plasma and spleen samples were harvested at 0, 3, 18, and 24 h post-infection. In a separate infection model, mice were intratracheally instilled with *Pseudomonas aeruginosa* (1 × 10^7^ CFU per mouse), and spleen samples were collected at 0, 18, 24, and 48 h post-infection.

To induce sterile inflammatory responses, mice were intraperitoneally injected (i.p.) with lipopolysaccharide (LPS, 0.5 mg/kg), and plasma and peritoneal lavage fluid were collected at 0, 2, 8, and 24 h post-injection (plasma was additionally collected at 36 h and 48 h post-injection). In parallel, mice received intratracheal administration of poly(I:C) (2.5 mg/kg) once daily for five consecutive days, and plasma samples were collected on day 6.

For metabolite extraction, plasma samples were mixed with four volumes of methanol: acetonitrile (1:1, v/v) for protein precipitation and centrifuged at 13,000 × g for 15 min at 4 ℃. Supernatants were collected and dried under vacuum. Spleen and lung tissues were weighed, snap-frozen in liquid nitrogen, and homogenized. Tissue lysates were extracted with 1 ml of 80% methanol, vortexed, sonicated, and centrifuged, and the resulting supernatants were dried under vacuum. Dried extracts were reconstituted in 50% acetonitrile prior to analysis.

GGPP levels were quantified by ultra-high-performance liquid chromatography–tandem mass spectrometry (UPLC–MS/MS). Chromatographic separation was performed on an XBridge BEH C18 column (2.1 × 100 mm, 2.5 μm) using a binary mobile phase consisting of 10 mM ammonium acetate with 0.1% ammonium hydroxide (pH 9.0) as mobile phase A and acetonitrile containing 0.1% ammonium hydroxide as mobile phase B. The injection volume was 2 μl.

Mass spectrometric detection was carried out on a SCIEX Triple Quad 7500 system equipped with an electrospray ionization source operating in multiple reaction monitoring mode under positive and negative ionization. The MRM transition for GGPP was m/z 449.2 → 79 with a collision energy of −50 V. Source parameters were as follows: ion source temperature 400 ℃; curtain gas 40 psi; ion spray voltage ±2500 V; nebulizer gas 35 psi; auxiliary gas 60 psi. Data were acquired and analyzed using SCIEX OS software (v3.1.6).

#### Mouse immunizations

Liposomal formulations were prepared via microfluidic mixing, combining an ethanol lipid phase with an aqueous PBS or drug-containing phase to form lipid nanoparticles. Microfluidic mixing was performed at a total flow rate of 12 ml/min with an aqueous-to-organic phase volume ratio of 3:1. For AS01, Lipo-MPLA, and Lipo-93+MPLA, the ethanol lipid phase contained DOPC, cholesterol (CHO), and MPLA at a mass ratio of 20:5:1. For Liposome and Lipo-93, the ratio was DOPC:CHO = 4:1. The aqueous phase contained PBS with either 0.2 mg/ml QS21 (AS01), 1.0 mg/ml TH-Z93 (Lipo-93 and Lipo-93+MPLA), or PBS alone (Lipo and Lipo-MPLA). Residual ethanol was removed by dialysis using a 10 kDa cutoff membrane against PBS. AS01 samples were further sterilized by filtration through a 0.22 μm PVDF membrane.

Six-week-old female C57BL/6 (OVA) or BALB/c mice (VZV-gE) were immunized using a prime–boost regimen. On day 0, mice received 100 μl of antigen formulated in PBS, either alone or in combination with the indicated adjuvants. OVA (5 μg per mouse) was administered intramuscularly (i.m.), whereas VZV-gE (5 μg per mouse) was delivered subcutaneously. Booster immunizations were performed on day 21 or day 28 as specified.

For humoral immune response analysis, blood samples were collected at the indicated time points and sera were isolated by centrifugation and stored at −80 ℃. Antigen-specific antibody titers were determined by ELISA. Plates were coated overnight at 4 ℃ with OVA antigen diluted in carbonate buffer (pH 9.6), blocked with 2% BSA in PBS, and incubated with serially diluted serum samples. HRP-conjugated goat anti-mouse IgG(H+L) or IgG2c secondary antibodies were used for detection. Following OPD substrate development and termination with 2 M H2SO4, absorbance was measured at 492 nm. Endpoint titers were defined as the highest serum dilution yielding an optical density greater than twofold above background.

For cellular immune response analysis, peripheral blood mononuclear cells, splenocytes, or lymph node cells were isolated and prepared as single-cell suspensions. After red blood cell lysis, cells were adjusted to 1 × 10^6^ cells/ml. For VZV-gE-specific response analysis, cells were stimulated with gE peptide pool (158 μg/ml) for 2 h at 37 ℃ with 5% CO2, followed by incubation with brefeldin A (10 μg/ml) for an additional 4 h. For Th17 response analysis, cells were stimulated with PMA (50 ng/ml) and ionomycin (1 μM) for 2 h at 37 ℃ with 5% CO2, followed by incubation with brefeldin A (10 μg/ml) for an additional 4 h. Cells were stained with anti-CD16/32 for Fc receptor blocking and surface antibodies against CD4. After fixation and permeabilization (BioLegend), intracellular cytokine staining was performed. Samples were analyzed on a BD LSRFortessa X-20 flow cytometer and data were processed using FlowJo 10.8.1 software.

For enzyme-linked immunospot assay (ELISpot), ELISpot was measured by ELISpot Flex: Mouse IL-2 (ALP) (Mabtech, 3441-2A) according to the manufacturer’s instructions. Splenocytes (2 × 10^5^ cells/well) were incubated in 100 µl complete RPMI-1640 medium containing 5 μg/ml OVA323-339 antigen in the IL-2 ELISpot plate (Mabtech, 3441-2A) for 24 h at 37 ℃. Spot measurement and analysis were conducted on an ELISpot reader (AID).

#### Quantification and statistical analysis

All results are expressed as the mean ± SEM. Statistical significance was determined by unpaired t-tests or paired t-test for two groups. For tests of statistical significance involving comparison of three or more groups, *p* values were calculated by one-way ANOVA tests. For the survival studies, a Log-Rank (Mantel-Cox) test was used. *p* values of 0.05 or less were considered statistically significant and denoted as follows: \**p* < 0.05, \*\**p* < 0.01, \*\*\**p* < 0.001, \*\*\*\**p* < 0.0001. Statistical analysis was performed using GraphPad Prism.

---

**Table S1.**
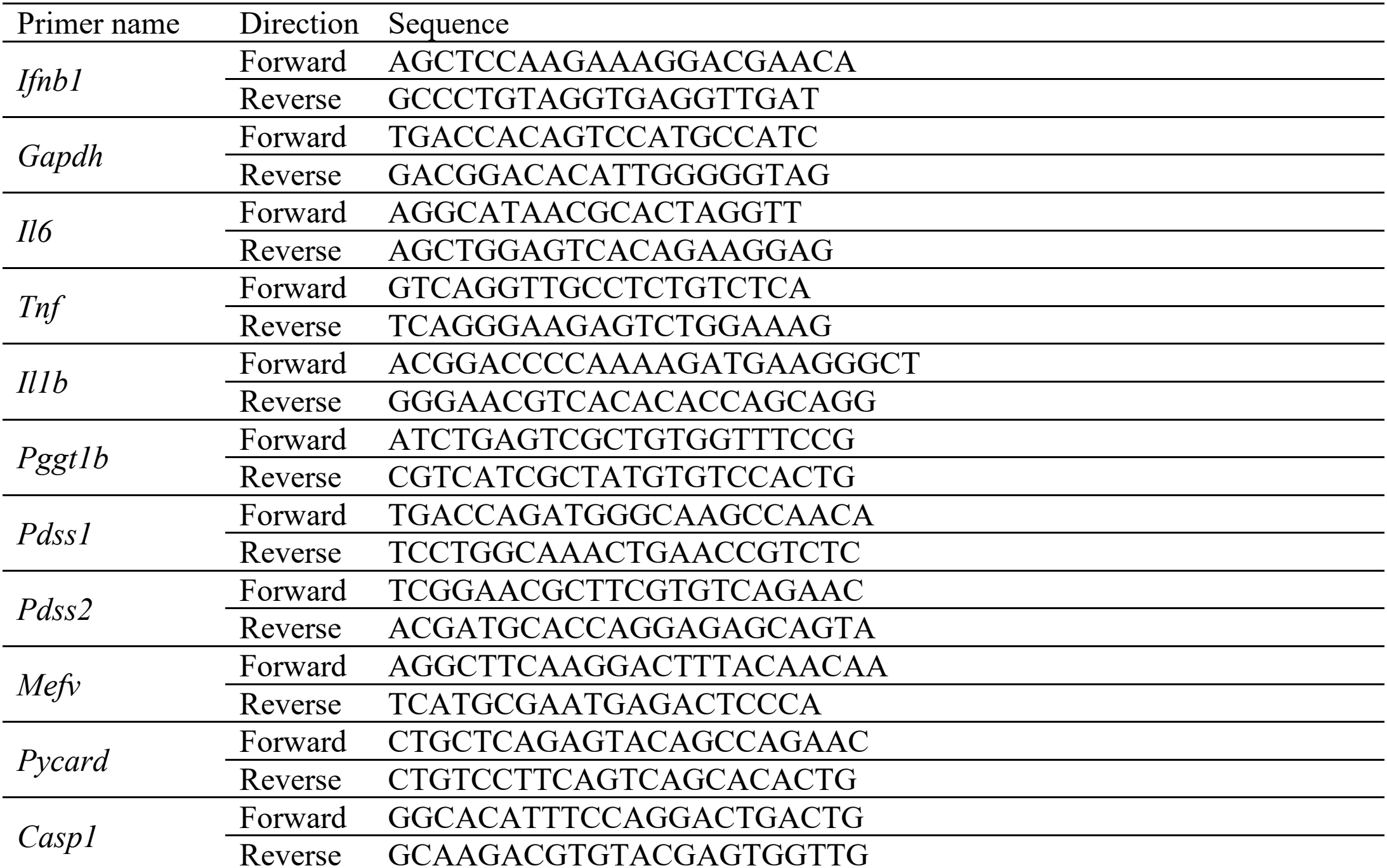
qPCR primers.

